# Deciding while walking - extended action-planning horizon in premotor cortex for remote targets

**DOI:** 10.64898/2026.12.10.772905

**Authors:** Irene Lacal, Zurna Ahmed, Jonas Dehning, Johannes Zierenberg, Viola Priesemann, Alexander Gail

**Affiliations:** Sensorimotor Group, German Primate Center, Göttingen, Germany; Leibniz ScienceCampus Primate Cognition, Göttingen, Germany; Georg-Elias-Müller-Institute for Psychology, Georg-August-Universität Göttingen, Germany; Institute of Computer Science, Georg-August-Universität Göttingen, Germany; Max Planck Institute for Dynamics and Self-Organization; Göttingen, Germany; Institute for the Dynamics of Complex Systems, Georg-August-Universität Göttingen, Göttingen, Germany; Bernstein Center for Computational Neuroscience, Göttingen, Germany

## Abstract

Foraging requires animals to select among action goals that lie beyond immediate reach, often while moving. How the primate motor cortex supports such decisions remains unclear. Using wireless intracortical recordings, we compared primary motor cortex and dorsal premotor cortex in rhesus macaques choosing between two targets before or while walking toward them. Primary motor cortex mainly reflected arm movements supporting locomotion and immediate adjustments to body motion. Dorsal premotor cortex instead represented the emergence and dynamic updating of choices between distant goals while tracking body position and orientation throughout the approach. These findings reveal an extended action-planning horizon in dorsal premotor cortex, expanding its well-established role in sensorimotor decision-making for immediate arm movements to the selection of remote action goals across broader spatiotemporal scales.

## Main Text

Foraging requires animals to select among distant action goals and flexibly adjust ongoing movement as new information becomes available. Hence, this behavior relies on an extended action-planning horizon over which action choices can be made, maintained, and updated.

Recent technological advances have expanded the study of the neural basis of primate behavior by enabling neural recordings during complex, unconstrained behaviors, including locomotion (*1–3*), navigation (*4–6*), action repertoires (*7*, *8*), foraging (*9*, *10*), memory (*11*), cognition (*12*) and social interactions (*13*, *14*). However, the neural basis of this extended planning horizon and its interplay with ongoing movement control, particularly during naturalistic whole-body behavior, remain unexplored.

Here, we investigate how the primary motor cortex (M1) and the dorsal premotor cortex (PMd) support sensorimotor decisions across an extended action-planning horizon when rhesus monkeys decide among distant foraging targets before or while walking.

The functional roles of M1 and PMd in sensorimotor decision-making have been characterized primarily in chair-seated rhesus macaques performing discrete near-space actions, in tasks that require action-related decisions to be made before movement execution. These studies show that: M1 is primarily associated with motor preparation and execution (*15–18*), although several studies also implicate M1 in action selection (*19–23*); PMd is involved in sensorimotor transformations linking sensory information and abstract rules to reach plans (*24–27*), motor preparation (*15–17*, *28*, *29*), and action selection among competing alternatives (*19*, *21–23*, *26*, *27*, *30*).

Unconstrained paradigms have shown that both M1 and PMd also correlate with arm movements during locomotion on a treadmill (*1*, *31*). Going beyond evidence on near-space interactions, initial evidence suggests that PMd, but not M1, might represent action goals beyond immediate reach when unambiguous targets located at a short distance are cued before walking onset (*32*).

Thus, it remains unclear how M1 and PMd support decisions about distant action goals across an extended action-planning horizon, particularly when deciding while walking, i.e., when action goal selection co-occurs with ongoing locomotion.

Neuroanatomical accounts of sensorimotor control propose that the evolutionary expansion and organization of the mammalian frontal cortex progressively extended the action-planning horizon from immediate interactions in near space toward more articulated action plans directed at distant action goals (*33*, *34*). Selecting among distant goals could therefore preferentially engage more anterior regions of the primate frontal cortex, supporting planning over longer spatiotemporal scales. We hypothesized that, while M1 and PMd share a role in selecting, preparing, and executing limb movements that support near-space interaction and locomotion, PMd additionally tracks and updates information about distant action goals during ongoing whole-body movement, thereby exhibiting a broader action-planning horizon.

## Choosing while and before walking

To investigate how M1 and PMd contribute to decisions about distant action goals during full-body behavior, we recorded neural activity and whole-body motion in rhesus macaques performing a walk-and-reach choice task. Monkeys selected between two differently valued distant targets before or while walking toward them. The data were recorded in the Exploration Room, a large modular environment designed for testing freely moving monkeys (see Materials and Methods and fig. S1).

## Choice signal before and after walking

We first analyzed the “choosing before walking” condition (BEFORE), in which monkeys were informed of the values of two potential targets while sitting and, after a delay, started walking toward the chosen target (Fig. 1A, Materials and Methods). This condition resembles classical memory-guided action-selection paradigms in which value-based choice precedes movement execution. However, unlike chair-seated tasks with near-space interaction, the reward-earning action (arm-reach) and associated choice outcome (reward) here remain delayed until the distant target is reached, i.e., continued action was required to achieve the goal.

**Fig. 1.**
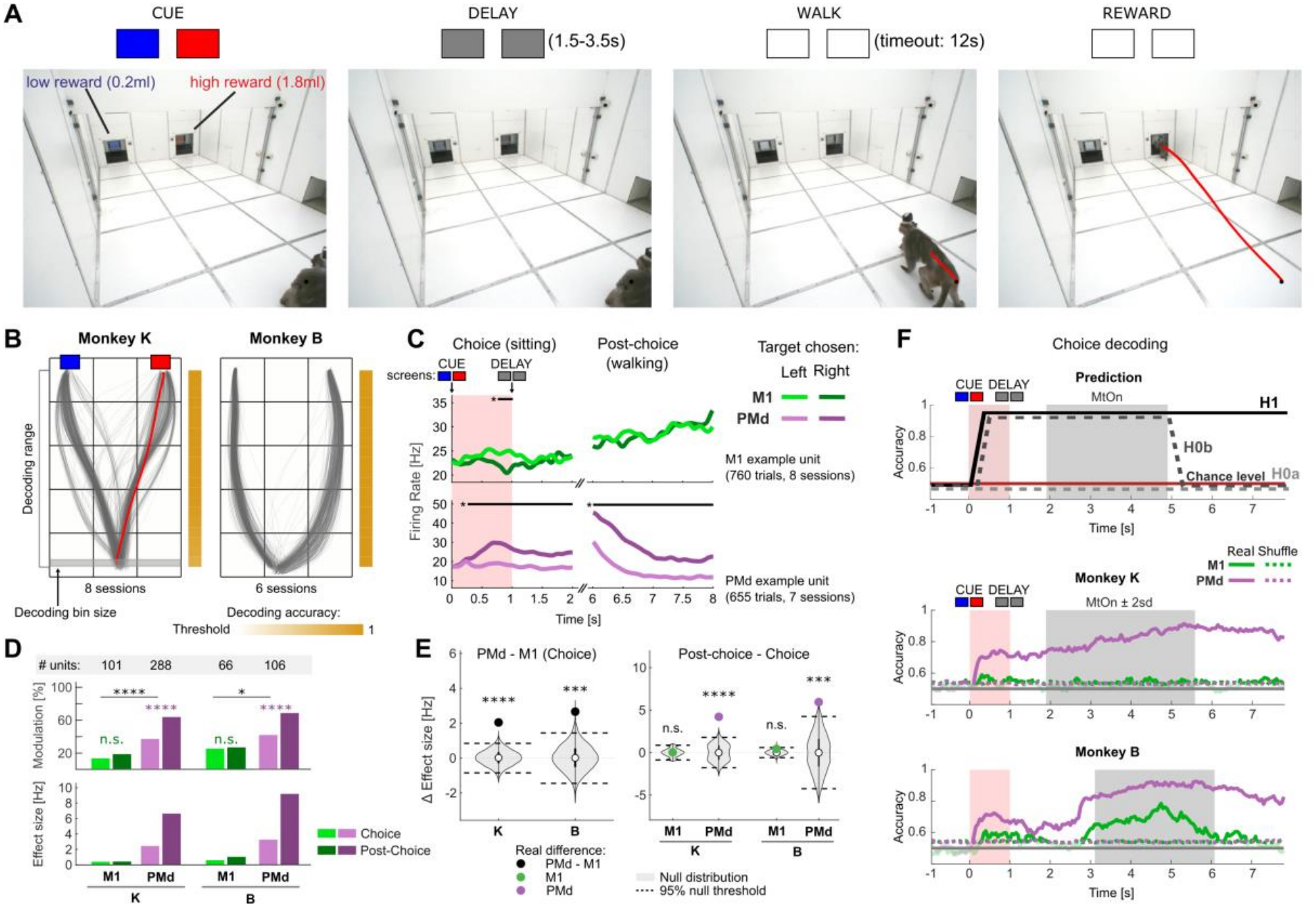
Neural dynamics of choosing before walking. (**A**) Trial timeline for the BEFORE condition (example trial; monkey K). Movement trajectory overlayed, color-coded based on target preference. (**B**) Walking trajectories for monkeys K (759 trials) and B (683 trials), pooled across sessions (top-down view). The vertical bar indicates cross-validated SVM binary decoding accuracy for predicting final choice from the evolution of the walking trajectory from movement onset to movement offset. White = accuracy below shuffled-control threshold. (**C**) Neural activity aligned to CUE onset in the choice and the post-choice epochs, averaged separately for left and right choice trials (example neurons; monkey K). Red shading indicates the CUE period (from -2s to +2s). Black horizontal lines indicate significant left-right difference (time-resolved cluster-based two-sided Mann–Whitney U test, 100 permutations; see Methods). Additional example neurons are shown in Extended Data Fig. 4. (**D**) Top: Percentage of choice-modulated neurons (in black: two-sided Fisher’s exact test for comparisons between areas within the choice time window; color-coded: two-sided McNemar’s exact test for comparisons between choice and post-choice for each area); n = number of neurons. Bottom: bias-corrected population choice-modulation effect size. (**E**) Effect size comparison between (left) areas within the choice epoch, and choice and post-choice epochs (right) for each brain area (two-sided permutation test, 10,000 permutations). (**F**) Time-resolved decoding of choice. Gray shading indicates mean walking onset ±2 s.d. Top: We hypothesized that distant target choice would be reflected by a sustained increase in decoding accuracy following CUE onset (H1). If decoding accuracy did not increase (H0a) or showed only a transient increase around walking onset (H0b), distant target choice was not represented. Middle/bottom: Decoding results for M1 and PMd in both monkeys. Across panels: * = p < 0.05; ** = p < 0.01, **** = p < 0.0001.

The animals performed between 96 and 165 successful BEFORE trials per session, and selected targets according to their value rather than their spatial location, choosing the higher-value option regardless of whether it was presented on the left or right side (fig. S2A). From the first spatial bin after movement onset, the animal’s target choice could be decoded (SVM classifier) from the lateral position and the movement direction with accuracy significantly above the shuffled-control threshold (Fig. 1B). This indicates that both monkeys committed to a choice before walking, as expected from this task condition, and exhibited only a few changes of mind.

Previous evidence suggests that both M1 and PMd reflect action selection when monkeys select a target before acting (*19*, *20*, *22*). Thus, we expected that neural activity in both areas would exhibit choice-related modulation before walking onset. To test this, we compared single-neuron activity between left- and right-choice trials during the choice epoch (two-sided Mann–Whitney U test; Fig. 1C, left side and fig. S3). The choice epoch was defined as the time window from cue onset (CUE) to 1 s after the onset of the delay period (CUE + 2 s). We identified choice-modulated neurons in both areas (Fig. 1D, top) with higher prevalence in PMd compared to M1 (two-sided Fisher’s exact test; monkey K: M1 = 13%, PMd = 36%, P < 0.0001; monkey B: M1 = 24%, PMd = 41%, P = 0.0300). Likewise, the bias-corrected population effect size of the choice modulation was greater in PMd than in M1 (two-sided permutation test; monkey K, P < 0.0001; monkey B, P = 0.0004; Fig. 1D, bottom, Fig. 1E left, and table S1).

Thus, while choice-related activity was detectable in single neurons in both areas during the initial target choice phase, it was stronger and more prevalent in PMd.

Because target choice modulated neural responses already before movement onset and was immediately expressed in the initial walking trajectory (Fig. 1 B to E), we next asked how this choice-related neural modulation evolved once the animal had committed to a target and begun approaching it, but had not yet reached it. To quantify choice modulation during target approach in the BEFORE condition, we selected a late post-choice epoch (Fig. 1C, right side, and fig. S3) individually for each monkey to account for differences in total movement times (see Materials and Methods and fig. S2 B and D). The percentage of choice-modulated neurons (Fig. 1D, top) in M1 remained low (monkey K: 18%, monkey B: 26%) and did not change significantly between the choice and the post-choice time windows (two-sided exact McNemar test; monkey K: P = 0.4421, monkey B: P = 1.000). In contrast, the prevalence of choice-modulated neurons increased markedly in PMd (monkey K: 63%, monkey B: 67%; two-sided exact McNemar test; P < 0.0001 for both monkeys). Similarly, the bias-corrected population effect size increased from the choice to the post-choice epoch in PMd, but not in M1 (two-sided permutation test; M1 monkey K, P = 0.9457; PMd monkey K, P < 0.0001; M1 monkey B, P = 0.1573; PMd monkey B, P = 0.0002; Fig. 1D, bottom, Fig. 1E left, and table S2)

Thus, even after commitment to the selected walking path, choice-related signals in individual neurons persisted and became more prevalent and stronger than those observed before movement onset in PMd, while they remained weaker and did not increase in M1.

## Strong, sustained choice signal in PMd

So far, we have shown that PMd exhibited long-lasting choice modulation when choosing before walking, while a less prevalent and weaker modulation was found in M1. We next asked whether this modulation reflected the preparation of the immediate movement used to implement the choice or a sustained choice signal reflecting the chosen distant action goal (Fig. 1F). If it reflected a difference in the immediately pending movement, population-level decoding should remain at chance when initial movements are similar across choices (H0a; monkey K) or increase transiently and decline around movement onset (MtOn; see Materials and Methods) when initial movements differ (H0b; monkey B; Fig. 1B). Conversely, a sustained choice signal (H1) should emerge after cue onset and persist throughout the trial (Fig. 1F).

To test these hypotheses, we trained a time-resolved SVM classifier (250 ms windows, 50 ms step) to decode the monkeys’ choice from the population neural activity spanning from 1 s before CUE onset to 8 s afterward within each session (Fig. 1F). This time window captured also the target approach while remaining within the walking period in all monkey B trials and in 96% of monkey K trials (fig. S2D). Decoding performance from M1 remained near chance throughout in monkey K. In monkey B, M1 showed only a weak and transient increase following cue onset, and an intermediate increase around walking onset. In contrast, in both monkeys decoding performance in PMd rose above the shuffled-control threshold shortly after cue onset, increased further around walking onset, and remained elevated thereafter.

Control analyzes aligned to movement onset indicated that the transient decoding improvement in M1 for monkey B reflected differences in the initial movement for left and right choices rather than a sustained choice signal (fig. S4A).

Taken together, the results of the BEFORE condition reveal a clear, sustained choice signal in PMd in both monkeys during the continued approach of the chosen target. M1 instead exhibited much weaker and more transient signals linked to differences in initial movement for left and right choices.

## Variable paths for mid-movement choices

To investigate target selection during ongoing locomotion, we analyzed the “choosing while walking” condition (WHILE) in which target values were disclosed after the monkeys started walking (Fig. 2A, Materials and Methods). This task condition allowed us to distinguish neural correlates of target choice from those associated with whole-body navigation and locomotor limb movements, and to examine how these signals are integrated as target selection unfolds during ongoing locomotion.

**Fig. 2.**
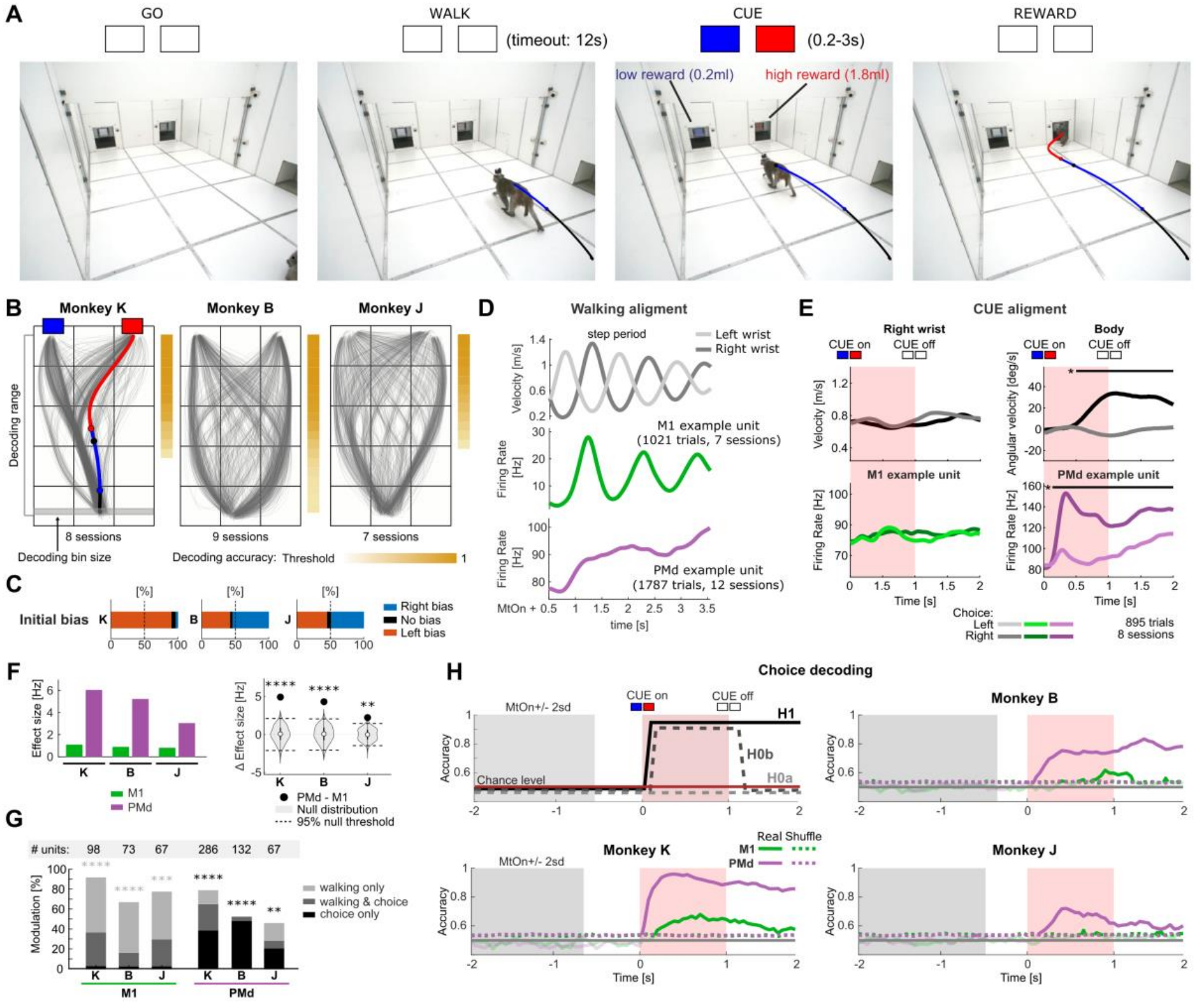
Neural dynamics of choosing while walking. (**A**) Trial timeline for the WHILE condition (example trial; monkey K). Movement trajectory overlayed, color-coded based on target preference changes along the path (see Methods). (**B**) Walking trajectories for monkeys K (895 trials), B (947 trials), and J (814 trials) pooled across sessions (top-down view). The vertical bar indicates cross-validated SVM decoding accuracy for final choice from the evolution of the walking trajectory. Conventions as in Fig. 1B. (**C**) Initial walking bias computed as the angular deviation from the midline of the monkey’s average position in the 1.5s following movement onset. (**D**) Right and left wrist velocities and neural activity, aligned to movement onset (MtOn) +0.5s, averaged across trials (example neurons; monkey K). (**E**) Top: right wrist velocity and change in body orientation (negative values for left rotation, positive for right); bottom: neural activity (example neurons, monkey K). Data aligned to CUE onset and averaged separately for left and right choice trials. Black horizontal lines represent segments of significant left-right difference (Mann–Whitney U test, 100 permutations). (**F**) Left: bias-corrected population choice-modulation effect size. Right: effect size comparison between brain areas for each monkey (two-sided permutation test, 10,000 permutations). (**G**) Percentage of neurons modulated by walking, choosing, or both (two-sided Fisher’s exact test; grey asterisks: M1 vs PMd for walking only; black asterisks: M1 vs PMd for choice only). (**H**) Time-resolved decoding of choice from neural activity aligned to CUE (from -2s to +2s). Dotted lines indicate the significance threshold obtained from shuffled data (95th percentile) for each brain area; decoding accuracy below threshold is shown as transparent lines. We hypothesized that distant target preference would be reflected by a sustained increase in decoding accuracy following CUE onset (H1). If decoding accuracy did not increase (H0a) or showed only a transient increase around movement onset (H0b), distant target preference was not represented. Across panels: * = p < 0.05; ** = p < 0.01; **** = p < 0.0001.

As in the BEFORE condition, monkeys reliably chose the high-value target and performed between 87 and 205 trials per session (fig. S2E).

The movement trajectories indicated that all three monkeys tested in this condition made their target choice during ongoing movement. This is evident from the late emergence of above-threshold decoding accuracy when predicting the target choice with an SVM classifier from the lateral position and orientation of the animals during target approach (Fig. 2B). The trial-by-trial movement trajectories varied within and between individuals, consistent with our goal of eliciting dynamic movement patterns that resemble those observed during naturalistic foraging decisions. Despite this variability, each monkey adopted a characteristic target-approach strategy (Fig. 2 B and C). Monkey K typically initiated movement with a leftward bias and adjusted its trajectory only after reward contingencies were revealed. By contrast, monkeys B and J varied between leftward and rightward initial movement directions (Fig. 2C), generally avoiding the central open space and subsequently confirming or correcting their initial walking direction by crossing the room at different locations depending on cue latency.

In summary, all monkeys flexibly adjusted their trajectories to express reliable value-based choices during locomotion, allowing us to study the integration of the target selection process and consequent path adjustment with the ongoing walking movements.

## Walking and choice-modulated neurons

In the WHILE condition, target selection unfolded during the ongoing movement. Therefore, we expected choice-related activity to overlap with neural signals associated with walking, which have previously been described in both M1 and PMd (*1*, *31*). Hence, we quantified both walking- and choice-related modulation to compare their relative prevalence across areas in this more dynamic context.

Neurons were classified as walking-modulated based on matching periodicity between neural and behavioral activity patterns. We aligned neural and behavioral data to movement onset (MtOn; Fig. 2D) and tested for walking-related modulation in a time window defined from 500 ms after MtOn to 90% of the shortest walking duration across trials for each monkey (see Materials and Methods). Despite varying trajectories, walking cycles were highly consistent across trials, with alternating left- and right-wrist velocity peaks (Fig. 2D). Because locomotor velocities were highly correlated across effectors and effector specificity was not a focus of the present study, all analyses used right wrist velocity (contralateral to the recording sites in all animals) as a representative locomotor variable. Individual neurons showed correlated sinusoidal firing rate patterns during walking (Fig. 2D and fig. S5 A and B).

We then analyzed neural activity from CUE to CUE + 2 s to analyze choice-related activity (Fig. 2E). Because cue onset was independent of walking phase, left- and right-choice trials showed no significant differences in wrist velocity when aligned to cue onset, while body orientation diverged according to the chosen target approximately 500 ms after cue onset (two-sided Mann–Whitney U test, cluster-based permutation test; Fig. 2E top). Consistent with the balanced wrist velocity between left and right, some neurons showed little or no choice-related modulation (Fig. 2E bottom; M1 example neuron and fig. S6). In contrast and consistent with the diverging body orientation, other neurons differentiated left and right choices in a sustained fashion (PMd example neuron; Fig. 2E bottom and fig. S6). In some neurons, this divergence persisted even as the left–right difference in body angular velocity decreased (fig. S6). This finding is consistent with our observation in the post-choice epoch of the BEFORE condition, which showed that sustained choice modulation during late walking cannot be fully explained by the transient body movements associated with the early choice implementation.

The percentage of neurons modulated by walking and/or choice revealed a clear functional dissociation between areas. Walking modulation was more prevalent in M1 than in PMd (fig. S5C; two-sided Fisher’s exact test, P < 0.0001 for all monkeys; monkey K: M1 = 89%, PMd = 40%; monkey B: M1 = 64%, PMd = 5%; monkey J: M1 = 75%, PMd = 25%). “Walking-only” modulation was also more frequent in M1 than in PMd (Fig. 2G; monkey K, P < 0.0001; monkey B, P < 0.0001; monkey J, P = 0.0004). By contrast, choice modulation was more prevalent in PMd than in M1 in two out of three monkeys (two-sided Fisher’s exact test; monkey K: M1 = 37%, PMd = 65%, P < 0.0001; monkey B: M1 = 16%, PMd = 52%, P < 0.0001; monkey J: M1 = 30%, PMd = 28%, P = 1; fig. S5C). “Choice-only” modulation was more prevalent in PMd than in M1 for all monkeys and extremely rare in M1 (Fig. 2G; monkey K, P < 0.0001; monkey B, P < 0.0001; monkey J, P = 0.0024). As in the BEFORE condition, the bias-corrected population effect size was greater in PMd than in M1 (two-sided permutation test; monkey K, P < 0.0001; monkey B, P < 0.0001; monkey J, P = 0.0017; table S3; Fig. 2F).

Together, the single-neuron results in the WHILE condition reveal a strong functional dissociation between the two areas, with M1 neurons predominantly associated with ongoing locomotion and PMd neurons carrying stronger and more selective signals related to target choice.

## Transient vs sustained choice signals

As in the BEFORE condition, PMd and, to a lesser extent, M1 exhibited choice modulation in the WHILE condition. We next asked whether these signals reflected sustained choice-signals for distant action goals or immediate adjustments of the walking path following the CUE. Accordingly, choice decoding should remain at chance in the absence of either signal (H0a), increase transiently if related to walking-path adjustments (H0b), or emerge after cue onset and persist if reflecting a sustained choice-signal (H1; Fig. 2H). Based on the BEFORE condition, we expected at most transient decoding in M1 and sustained decoding in PMd.

To test these hypotheses, we trained a time-resolved SVM classifier (250-ms windows, 50-ms step) to decode the monkeys’ choice from the neural activity spanning from CUE - 2 s to CUE + 2 s. Consistent with H1, PMd decoding rose above the shuffled-control threshold shortly after cue presentation and remained significantly elevated for all three monkeys (Fig.2h). In contrast, the M1 decoding showed no (monkey J; H0a) or only a minimal transient increase (monkey B; H0a/b) following cue onset, which was more pronounced and lasting in monkey K (H0b).

Because monkey K showed a unilateral left bias in initial movement, the target choice was consistently associated with either continuing along the initial path or turning right. In contrast, in monkeys B and J the same choice could involve a leftward turn, a rightward turn, or no turn, depending on the initial movement direction (Fig. 2C). To test whether M1 activity reflected a walking-path adjustment (turn vs no turn), we repeated the decoding separately for trials with leftward and rightward initial movement directions in monkeys B and J. The resulting decoding profiles reproduced those obtained from the full trial set (fig. S4B), indicating that M1 did not show a transient choice-decoding increase attributable to a walking-path adjustment in these two monkeys.

Together, these population-level decoding results reveal that, when monkeys chose while walking, choice-related signals in M1 were either absent or transiently associated with walking-path adjustments, whereas PMd choice signals were strong and long-lasting.

## Walking- and choice-related population dynamics

So far, we examined walking- and choice-related activity using temporal alignments that preferentially emphasized the respective process: movement onset (MtOn) for walking and cue onset (CUE) for choice (Fig. 2). To focus on their integration, we aligned the data to the time of commitment (TOC), which provided a walking-cycle-dependent behavioral expression of the monkey’s target choice (Fig. 3). To extract TOC on a single-trial basis, we used a Bayesian model to detect change points in target preference along the entire walking trajectory. We defined TOC as the change point corresponding to the monkey’s reward-informed target choice (Fig. 3A; see fig. S7 and Materials and Methods for details).

**Fig. 3.**
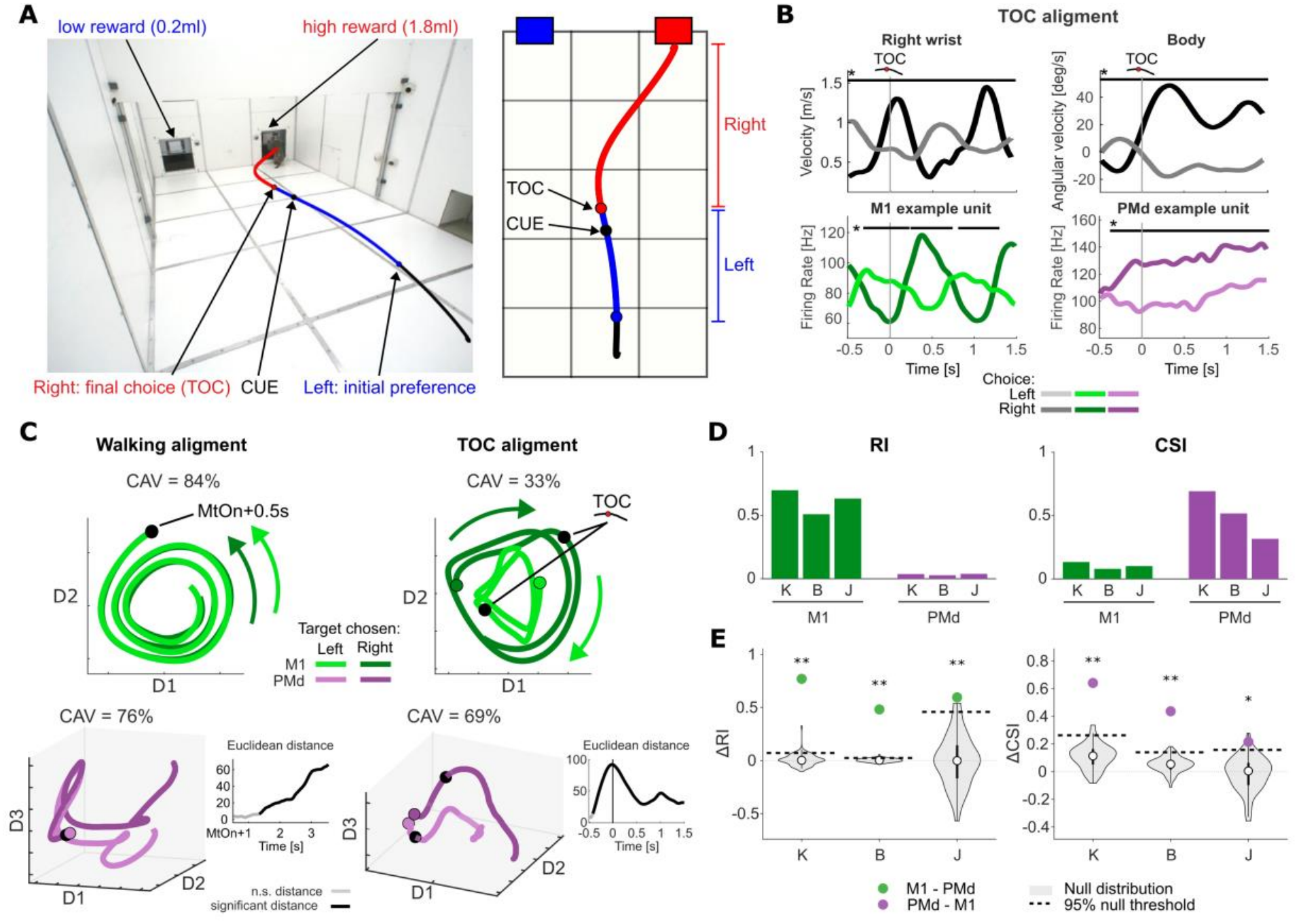
Population neural dynamics for walking and choice. **(A)** Left: example trial video frame at screen touch, with the superimposed movement trajectory showing target-preference segments and change points and TOC. Right: schematic 2D top view of the same trajectory. The time of commitment (TOC) corresponds to the behavioral expression of the final target choice during locomotion and defines the reference point for the analyses shown in panels C to E. (**B**) Right wrist velocity, body orientation, and activity of example M1 and PMd neurons from monkey K, aligned to TOC (−500 ms to +1.5 s) and averaged across left- (n = 72) and right-choice (n = 379) trials. Black horizontal bars indicate periods of significant differences between left- and right-choice trials (cluster-based permutation test using the Mann–Whitney U statistic; 100 permutations). (**C**) Population dynamics of the example monkey (K) obtained using PCA and MCCA. M1 trajectories are shown in the first two shared dimensions. PMd trajectories are shown in the first three shared dimensions, alongside the time-resolved 3d Euclidean distance between the left- and right-choice trajectories. Left: population dynamics aligned to movement onset (MtOn+0.5 s) shown separately for each brain area and averaged across left- (n = 444) and right-choice (n=451) trials. Right: Population dynamics aligned to TOC (−500 ms to +1.5 s), shown separately for each brain area and averaged across left- (n = 72) and right-choice (n = 379) trials. (**D**) Rotation index (RI) and choice separation index (CSI) computed from TOC-aligned population trajectories for all monkeys and brain areas. (**E)** Statistical validation of the area differences in RI and CSI using neuron-label permutation tests. Differences in RI (M1 − PMd) and CSI (PMd − M1) for each monkey are shown against their respective shuffle null distributions. * = p < 0.05, ** = p < 0.01.

TOC was locked to the walking-cycle in all three monkeys. Around TOC, right-wrist velocity was anti-phasic for left and right choices (Fig. 3B, top), indicating that monkeys completed the ongoing step cycle before adjusting their trajectory toward the selected target. Specifically, they turned left when the right forelimb was on the ground and right when the left forelimb was on the ground. Walking-modulated neurons showed a corresponding anti-phasic activity (Fig. 3B, bottom). Body orientation diverged instead according to target choice, accompanied by a corresponding left–right divergence in the firing rate of choice-modulated neurons (Fig. 3B, right).

At the neural population level, for each monkey and brain area, we extracted low-dimensional activity using PCA and projected all sessions into a common shared space using MCCA (see Materials and Methods and fig. S8). When aligning data to MtOn, the first two MCCA shared dimensions in M1 accounted for most of the cumulative average variance (CAV; see Materials and Methods; monkey K: 84%; monkey B: 67%; monkey J: 85%) and formed cyclic trajectories that largely overlapped for left and right choices (Fig. 3C left and fig. S8B). In contrast, the first three MCCA dimensions in PMd clearly separated left and right choices, with their Euclidean distance significantly exceeding the shuffle-control threshold and accounted for most of the CAV (monkey K: 76%; monkey B: 71%; monkey J: 67%; Fig. 3C left and fig. S8B). Thus, even under the MtOn alignment that emphasizes the ongoing walking pattern, population dynamics were dominated by locomotor structure in M1 and by target choice in PMd.

We repeated the same analysis using the TOC alignment, where the behavioral expression of choice was locked to the walking cycle. TOC-aligned M1 population activity again formed cyclic trajectories in which now left and right choices evolved in anti-phase (monkey K: CAV = 33%; monkey B: CAV = 47%; monkey J: CAV = 57%), whereas PMd showed diverging trajectories based on target choice (monkey K: CAV = 69%; monkey B: CAV = 69%; monkey J: CAV = 68%; Fig. 3C right and fig. S8C). Thus, TOC provided the clearest alignment of simultaneous walking- and choice-related population dynamics, with the former dominating in M1 and the latter in PMd.

To quantify these observations, we computed a rotation index (RI) and a choice separation index (CSI) from the low-dimensional neural dynamics (see Materials and Methods) in the same TOC-aligned time window. The RI and CSI confirmed the double dissociation: RI was high in M1 but close to zero in PMd, whereas CSI was high in PMd and low in M1 (Fig. 3D). In all three monkeys, the observed differences in RI (M1–PMd) and CSI (PMd–M1) exceeded the 95th percentile of their respective null distributions (one-sided permutation test; see Materials and Methods and table S4; Fig. 3E).

Together, the neural population dynamics at the time when the animal commits to a target during walking reveal a clear dissociation between M1, predominantly reflecting the cyclic structure of ongoing locomotion, and PMd, exhibiting divergent dynamics associated with target choice.

## Decoding arm, body and target preference

Walking and choosing can be organized along three progressively longer action-planning horizons in time and space: immediate arm movements, whole-body orientation and relocation, and distant target selection. To investigate the involvement of M1 and PMd across these three levels, we decoded seven behavioral variables (Fig. 4A) from the neural activity of each area using a XGBoost decoder (500 ms time window; see Materials and Methods): right-wrist position (x_W_ and y_W_) and angular direction relative to the spine (θ_W_); center-of-mass position (x_B_ and y_B_) and spine orientation (θ_B_) relative to the room; target preference (pt; left or right). Target preference was reconstructed from the beginning of each walking trajectory, based on the initial bias and subsequent change points along the path, thereby capturing both target preference before cue onset and the final target choice (see Materials and Methods and fig. S7 A to C).

**Fig. 4.**
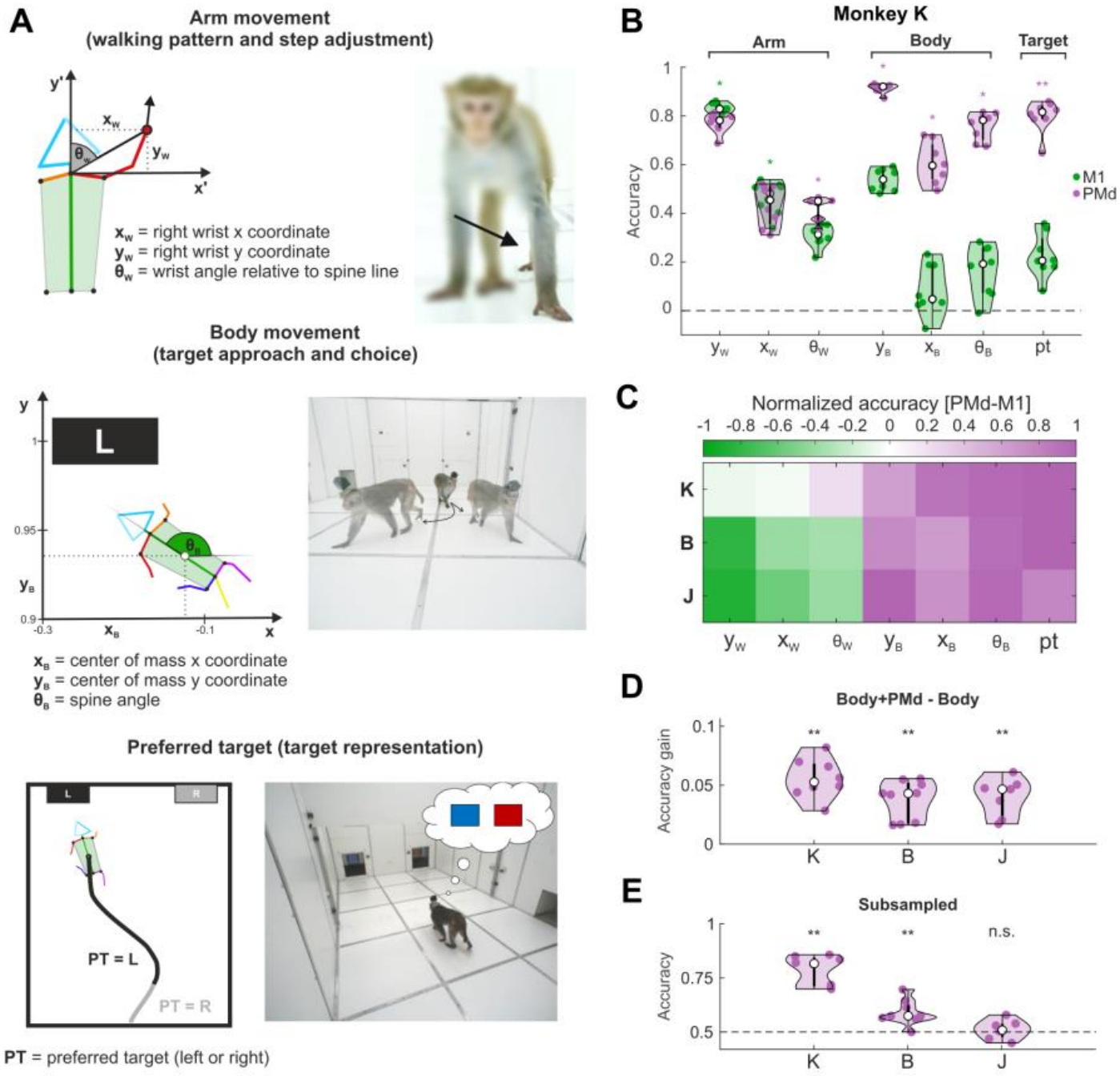
Continuous decoding of arm- and body-related kinematics and target preference. (**A**) Arm-movement: right-wrist x and y position and angle relative to the body (neck = (0,0), spine collinear to y’ axis). Body-movement: center of mass (CoM) x and y position and spine orientation in room coordinates. Preferred target: target preference (left or right), inferred from change points detected along each trial trajectory. (**B**) All variables were decoded continuously across concatenated trials using an XGBoost decoder (500-ms windows). Decoding accuracy for all variables is shown for one example monkey, K (n = 8). (**C**) Relative decoding accuracy between M1 and PMd for all variables and monkeys (difference normalized to the maximum accuracy difference between areas across all variables per each animal) (**D**) Gain in target-preference decoding accuracy from a model based on body kinematics (Body) to a model combining body kinematics and PMd activity (Body+PMd; one-sided Wilcoxon signed-rank test against zero). (**E**) Decoding accuracy for sub-sampled distributions to classify target preference (pt) independently from differences in body position and orientation (see Methods; one-sided Wilcoxon signed-rank test against 0.5). Across panels: * = p < 0.05, ** = p < 0.01.

Based on our results shown so far, we predicted that M1 would contribute primarily to arm movements, whereas PMd would contribute more strongly to whole-body movement and target preference representation.

Consistent with this prediction, decoding accuracy for arm variables was significantly higher in M1 than in PMd in all three monkeys, except for wrist angular direction in monkey K (two-sided Wilcoxon signed-rank test, tables S5-7; Fig. 4B and fig. S9A). In contrast, decoding accuracy for body position and orientation in the room, as well as target preference, were significantly higher in PMd than in M1 (two-sided Wilcoxon signed-rank test, Tables S5-7; Fig. 4B and fig. S9 A and B).

This double dissociation is summarized in Fig. 4C, which shows the normalized relative decoding strength of M1 and PMd across variables.

Together, the time-continuous decoding analysis confirms that M1 population activity predominantly reflected walking-related arm movement, whereas PMd additionally carried information about body movement and target preference relevant to guide the approach toward the selected distant target.

Because target preference covaried strongly with body position and orientation (Fig. 2B and fig. S9D, top), we asked whether PMd target preference decoding could be explained by these kinematic variables. We compared two XGBoost models: a Body model that decoded target preference purely from behavioral parameters, namely from body position and orientation, and a Body+PMd model that additionally included PMd neural activity. The Body model decoded target preference well above chance (0.5), confirming that body position and orientation carried substantial target preference information (fig. S9C). Nevertheless, adding PMd activity significantly improved decoding in all three monkeys (Fig. 4D; one-sided Wilcoxon signed-rank test against zero; monkey K, P = 0.0039; monkey B, P = 0.0020; monkey J, P = 0.0078; table S8), indicating that PMd contained target preference information beyond the information available from the three measured body variables.

Because PMd itself also carried body-position and orientation information, this improvement could nevertheless reflect the addition of this redundant information. We therefore performed a maximally conservative control by matching the distributions of body position and orientation between left- and right-target samples (see fig. S9D bottom, and Materials and Methods). This sub-sampling retained a small portion of the original data (9% for monkey K, 5% for monkeys B and J). Yet, PMd target preference decoding remained above chance in monkeys K and B, but not J (Fig. 4E; one-sided Wilcoxon signed-rank test against 0.5; monkey K, P = 0.0039; monkey B, P = 0.0039; monkey J, P = 0.2891; table S9). This was consistent with the weaker evidence for sustained PMd target-choice signals in monkey J (Fig. 2H and fig. S4B).

In conclusion, these two control analyzes suggest that PMd dynamically represents distant target preference in addition to tracking the animal’s current body state during target approach.

## Discussion

We investigated how M1 and PMd contribute to decisions about distant action goals before and while walking. Converging results from single-neuron activity, population dynamics and decoding showed that PMd exhibited a sustained target choice representation throughout approach and tracked the animal’s evolving body position and orientation. In contrast, M1 remained predominantly associated with the immediate limb movements during locomotion and only transiently reflected choice-related adjustments of body motion. These results support our hypothesis that PMd operates over a broader spatiotemporal action-planning horizon than M1.

Previous work has established roles for M1 and PMd in the selection, preparation and execution of immediately upcoming movements (*15–17*, *19*, *21–30*). Unconstrained paradigms further showed that both M1 and PMd contribute to locomotor behavior and express cyclic population dynamics during rhythmic arm movements towards predefined targets (*1*, *31*, *35*, *36*), while PMd can represent a distant target specified before a step-and-reach movement (*32*). However, these studies did not establish how a chosen target is maintained across an extended approach, or how M1 and PMd contribute to target selection and ongoing locomotion when they occur simultaneously. Our experiment addressed these gaps by testing monkeys on target choices both before and while walking.

In both conditions, information about a target chosen among two options persisted in PMd beyond the target-specific initiation or adjustment of the ongoing movement and throughout the protracted target approach, adding to previous findings on representation of unambiguous single targets at short distance (*32*). This sustained target choice representation extends the established role of the arm region of PMd beyond the preparation of immediately upcoming forelimb movements. Preparatory activity in M1 and PMd preceding an arm movement has been proposed to establish a neural state corresponding to the initial state of a dynamical system (*17*, *37*, *38*). In our walk-and-reach task, target choice information persisted across successive locomotor movements and, in the WHILE condition, was updated as animals committed to a choice based on new evidence. This suggests that PMd maintains information about distant action goals rather than only preparing the immediately upcoming action.

When the monkeys chose while walking, choice- and movement-related processes temporally overlapped, while the reward-earning action was still postponed. Under these concurrent demands, M1 remained mainly associated with walking-related arm kinematics, whereas PMd predominantly represented target choice and the evolving whole-body target approach, revealing a marked functional segregation between the two areas. This contrasts with evidence from chair-seated reaching tasks: when action selection is immediately followed by the reward-earning reach execution, PMd and M1 show largely overlapping choice-related dynamics (*20*, *22*). However, action selection and preparation of the pending arm reach are tightly intertwined in such tasks (*27*, *39*), potentially making area-specific contributions difficult to resolve. A non-exclusive alternative explanation why we find more pronounced task-dependent functional segregation could be that the functional specialization is obscured due to “echoing” between areas (*40*) in decisions tasks in which the decision process and movement execution do not overlap in time. In such tasks, motor-execution processes in M1 are not required during choice and, conversely, decision-related processes in PMd are not required during execution. Because of the strong reciprocal connectivity between the two areas, neural dynamics in the less task-engaged area may be driven more strongly by input from the other area than by its own internal dynamics. Naturalistic behaviors, in which multiple processes unfold concurrently, may therefore reveal functional segregation that is less apparent in tasks in which these processes take place sequentially (*41*).

The WHILE condition also revealed how target choice is embodied in the ongoing whole-body approach movement, both at the behavioral and neural level. Behaviorally, commitment to choice was synchronized with gait cycle: left- and rightward trajectory adjustments occurred at opposite phases of the gait cycle, minimizing the motor costs of turning (*42–44*). At the neural level, this embodiment was expressed differently in M1 and PMd. M1 circular population dynamics around the time of commitment for left and right choices differed in radius and rotational phase, which we interpret as reflecting the different postural adjustments required to implement left versus right turns. PMd, instead, encoded body position and orientation throughout target approach. Related navigation variables have been reported in primate frontal cortex during virtual and naturalistic navigation (*6*, *45*), but their relationship to target-choice signals has not been explored. Here, PMd representation of a dynamically changing target preference could not be explained by differences in body position and orientation alone. Thus, target preference in PMd was neither reducible to ongoing body motion nor represented as a purely abstract categorical variable, but may instead integrate the identity of the selected distant target with the animal’s evolving whole-body state to guide the movements required to reach it.

Together, our findings support a strong functional segregation between M1 and PMd during goal-directed behavior, corresponding to distinct action-planning horizons: M1 predominantly supports immediate movements, whereas PMd extends action-planning towards the selection and pursuit of distant goals. This organization aligns with neuroanatomical accounts proposing that the evolutionary expansion of frontal cortex progressively extended sensorimotor control from immediate interactions in near space towards increasingly flexible plans directed at distant goals (*33*, *34*). Differences in action-planning horizon across frontal motor areas may therefore provide a neural substrate for flexible, goal-directed behavior over progressively broader spatiotemporal scales.

## Acknowledgments

We thank Sina Plümer and Leonore Burchardt for their support with animal training and handling, and Klaus Heisig, Hendrik Eichenauer, Louis Frank, and Ralf Brockhausen for their help with setup development and maintenance. Lastly, we thank Dr. Benjamin Dann for his advice on neural data denoising and spike sorting.

## Funding

This work was supported by the following:

Leibniz Collaborative Excellence grant K265/2019 “Neurophysiological mechanisms of primate interactions in dynamic sensorimotor settings (PRIMAINT)”;

Deutsche Forschungsgemeinschaft (DFG, German Research Foundation) SFB 1528

“Cognition of Interaction” – project number 454648639;

Deutsche Forschungsgemeinschaft (DFG, German Research Foundation) GRK 2906 – project number 502807174.

## Author contributions

Conceptualization: IL ZA AG Methodology: IL ZA JD JZ AG Investigation: IL ZA Visualization: IL AG

Funding acquisition: AG VP Project administration: IL AG Supervision: AG VP

Writing – original draft: IL

Writing – review & editing: IL ZA JD JZ VP AG

## Data, code, and materials availability

Data and code for reproducing figures and statistics, and per-neuron statistical tables, are publicly available in the GRO.data repository. Further information and requests for resources should be directed to the corresponding author, Alexander Gail.

## Supplementary Materials

Materials and Methods Figs. S1 to S10

Tables S1 to S12

References (*46–56*)

## Overview of supplementary materials

## Materials and Methods

Fig. S1: Experimental setup, motion tracking and neural recordings

Fig. S2: Behavioral performance and timing distributions in the BEFORE and WHILE conditions

Fig. S3: Example choice-modulated neurons in the BEFORE condition Fig. S4: Controls for SVM choice decoding

Fig. S5: Walking and choosing modulation

Fig. S6: Examples of choice-modulated neurons in the WHILE condition Fig. S7: Estimation of change points and time commitment (TOC)

Fig. S8: Population dynamics for walking and choice across monkeys

Fig. S9: Continuous decoding for monkey B and J and body kinematic distributions Fig. S10: Semi-automatic tracking of unit identity across sessions

Table S1: Bias-corrected population choice effect size in the BEFORE condition compared between areas

Table S2: Bias-corrected population choice effect size in M1 and PMd in the BEFORE condition compared between epochs

Table S3: Bias-corrected population choice effect size in the WHILE condition compared between areas

Table S4: Neuron-permutation test

Table S5: Decoding accuracy comparison between M1 and PMd for monkey K Table S6: Decoding accuracy comparison between M1 and PMd for monkey B Table S7: Decoding accuracy comparison between M1 and PMd for monkey J Table S8: Decoding accuracy gain relative to zero

Table S9: Target decoding accuracy relative to chance

Table S10: Decoding accuracy relative to zero for monkey K Table S11: Decoding accuracy relative to zero for monkey B Table S12: Decoding accuracy relative to zero for monkey J

## Materials and Methods

### Experimental setup and behavioral task

The experiments were conducted in the Exploration Room, a modular experimental setup for unconstrained neurophysiology, sized 4.6 m (W) x 2.4 m (D) x 2.6 m (H). This environment features 18 video-cameras with synchronized video acquisition at 100fps. Two touchscreen-based kiosk systems, called XBIs (*46, 47*), were mounted in one of the short walls of the room (fig. S1A). The XBIs served as walk-and-reach targets by displaying visual cues, registering reaches via touch and dispensing fluid reward upon correct interaction. The task was programmed in MWorks (https://mworks.github.io/documentation/latest/index.html). One of the two XBI was set as a Task Controller (server), while the other one (client) was set to receive and send relevant events from and to the server XBI via a custom-written ethernet protocol. Task events were synchronized offline with the corresponding video and neural data (see sections below) via a TTL signal that was sent at the beginning (TTL = 1) and end (TTL = 0) of each trial by the task controller.

We trained animals to conduct a value-based binary choice task in two conditions: “choosing before walking” (BEFORE) and “choosing while walking” (WHILE). During the inter-trial time, the XBI screens were black. To start a trial, the monkey had to sit on a central position at the side of the room opposite the XBIs, at an equal distance of about 4 meters from the targets. A 20 x 20 cm capacitive sensor (“monkey detector”) was placed under the floor panel at the starting position for real-time detection of the animal. When the monkey sat in correspondence of the sensor, a timer for a 2s holding period started. After holding position continuously for this period, the two XBIs’ touchscreens changed in color (red and blue for BEFORE trials, white for WHILE trials), to signal the beginning of a trial. When the screens turned white (go signal), the monkey could start walking towards the two targets. To perform a trial successfully and gain a reward, the animal had to leave the starting position in time (“leave” timer) and reach a target and touch its screen within a pre-defined time window (“walking” timer). The duration of the leave and walking timers were 3 s and 8 s, respectively, for the younger (smaller and faster) monkeys K and J, and 5 s and 12 s for the older (bigger and slower) monkey B. If the monkey failed to move within these time limits, the trial was aborted and the screens turned black, signaling that the targets were no longer available for interaction. To start a new trial, the monkey had to reach and hold again the starting position.

In each trial, the two available quantities of reward (water), high (1.8ml) and low (0.2ml), were randomly associated with the left and right target, and cued to the animals by a transient change in their screen color (high = red; low = blue). Reward contingencies were revealed (CUE) before movement onset (BEFORE; Fig.1A) or during the approach movement (WHILE; Fig.2A). In the BEOFRE condition, the reward cue was presented at the beginning of the trial (for 1 s for monkey K, and 2.5 s for monkey B) and the go signal (white screens) appeared after an additional variable delay period (gray screens) of 1.5-2.5 s for monkey K and 2.5-3.5 s for monkey B. In the WHILE condition, the go signal appear at the very begging of the trial and the CUE was presented for 1 s between 0.2 and 3 s after the monkey had left the starting position.

After being familiarized with the setting for 1-2 weeks and trained to take the starting position, the three animals learned the reward contingencies autonomously and chose the high-reward target with higher likelihood reliably. Once they successfully performed the task (success rate > 70%) and had learned the reward contingencies, we recorded neural and motion data. We collected and analyzed 12 sessions from monkey K (4 BEFORE, 4 WHILE, and 4 mixed sessions containing interleaved BEFORE and WHILE trials), 15 sessions from monkey B (6 BEFORE and 9 WHILE), and 7 sessions from monkey J (all WHILE).

### Video data acquisition

Full-body movements were recorded at 100fps using the JARVIS Acquisition tool software (https://github.com/JARVIS-MoCap). Video data was acquired using five of the 18 Teledyne FLIR (Wilsonville, OR, USA) Blackfly S cameras (model number: BFS-U3-13Y3C-C; transmission: USB3; image resolution: 1280 x 1024 pixels; sensor size: 1.3 MP with 10 bit color depth, maximum temporal resolution 170fps) and 3.5mm FL wide angle low distortion lenses. The cameras were integrated into the walls of the room in an orientation-adjustable, animal-protected way by means of a costume-developed chassis (ExplorEye; fig. S1A). Each camera was powered by an external dedicated 5V supply. Two sets of nine cameras each were connected to two acquisition computers through 20m active USB extension cables. One of them worked as a server, i.e., it managed all camera settings and initiates recordings, while the other one (client) received input and trigger signals from the server. To enable frame-by-frame synchronized video recordings, each camera was connected via a BNC connector (extension of the camera GPIO wires connecting to the ‘input’ and ‘ground’ pins) to the same Teensy board triggered from the mWorks-based Task Controller. Each time the Task Controller issues a synchronization trigger, the Teensy records the trigger ID and timestamp on the main video acquisition PC. The synchronization trigger pulse number, frame number, and timestamp, was stored for offline synchronization of motion tracking data to the neural data and task events.

### Software for data preprocessing and analysis

We analyzed data using MATLAB 2023a (Mathworks Inc.). Continuous decoding analyses were performed in Python (Version 3.13).

### Behavioral data preprocessing

Behavior was quantified using five camera views: one top view, used as primary camera, and four middle-level views (fig. S1B). Videos were analyzed offline with DeepLabCut (*48*) to track the 2D coordinates and likelihood values for each of 21 body keypoints (fig. S1 C and D). A 10x15 squares checkerboard was used for video calibration (4cm side length per square). Multi-view 3D reconstruction was performed using Pose3D (*49*; likelihood threshold = 0.8). (fig. S1D).

Outliers were identified and removed for all keypoints. A keypoint was considered an outlier when it deviated from the median by three times the absolute median within a 1s second time window (sliding step: 10ms). All missing values were reconstructed with linear interpolation. Fluctuations in the key point data not ascribable to movement were smoothed with a moving average filter (250ms time window). To track the position of the monkeys’ body in the 3d space, we estimated the center of mass (CoM) by averaging the following key-points: neck, right and left shoulder, right and left hips, and base of the tail. To remove movement-related fluctuations (i.e., walking) from the CoM, a 4th-order low-pass Butterworth filter was used, with a cutoff frequency of 0.5Hz, which corresponded approximately to one walking step.

To study animal position in a room-centered reference frame, 3D-reconstructed keypoint data were rotated to align with the horizontal xy plane, defined by the short (x) and long (y) room dimensions. The origin was set at the intersection of the XBI midline and the monkeys’ average starting position, and coordinates were normalized to the y-extent of the walking paths.

To study arm movement in a body-centered reference frame, keypoints were measured relative to the coordinates of the neck and rotated so that the spine defined the y-axes with the positive direction in the animal’s heading direction. Finally, body-centered position data was normalized to the length of the spine.

We estimated the walking movement onset (MtOn) from the CoM velocity and acceleration profiles. Candidate onsets were defined as local acceleration peaks using a custom peak-detection algorithm, and MtOn was selected as the first candidate detected from 2 s before the go signal, whose corresponding CoM velocity exceeded 2 cm/s. Starting the search 2 s before the go signal allowed detection of anticipatory MtOn events. The velocity threshold was used to reject acceleration peaks caused by tracking noise or small postural fluctuations.

### Behavioral performance measures

Behavioral performance was quantified for each session using three measures. Success rate (SR) was defined as the percentage of successful trials relative to all trials, excluding trials in which the monkey was not engaged in the task. Such trials occurred when monkeys occasionally remained seated on, or near, the movement sensor during short breaks, inadvertently triggering new trials despite not actively performing the task. High-choice rate (HChR) was computed as the percentage of successful trials in which the high-value target was chosen. Right-choice rate (RChR) was defined as the percentage of successful trials in which the right target was chosen (fig. S2 A to E).

To determine whether monkeys would exhibit an initial bias for left or right at the beginning of each walking trajectory, we extracted the angle between the initial walking direction and the y-axis of the room. The initial walking direction is defined as the vector OP, where O is the average position of the monkey’s CoM from trial start to movement onset, and P the average position from movement onset to 1.5 s after movement onset (fig. S7A). A bias for the left and right target was assigned when the angle thus defined was lower than -5deg, or higher than 5deg respectively.

### Animals and surgery

Three male rhesus macaques (*macaca mulatta*) took part in the experiment: Monkey K, (7.0 kg, 8 years old), monkey B (14.5kg, 12 years old) and Monkey J (10.0 kg, 10 years old). All animals were housed in social groups of two male conspecifics in the facilities of the German Primate Center. In these facilities, cages exceed the minimal size requirements by German and European regulations, and are equipped with environmental enrichments, including wooden structures, climbing and hanging structures, and a turnover of various toys and devices. For implant care purposes, monkeys were firstly implanted with a titanium headpost. Following full recovery from this first surgery and after the training was completed, they were implanted with multi-electrode chronical arrays and a customized recording chamber (*50*) during a single sterile surgery under deep gas anesthesia and analgesia via an intravenous catheter. All animals were prophylactically treated with systemic antibiotics (cobactan, duphamox, or synulox) 1-day pre-surgery and 2–5 days post-surgery. Analgesia was refreshed on a 6- to 9-hours cycle continuously for up to three post-surgical days for non-craniotomy types of surgery (headpost implantation) and four to five postsurgical days for surgeries with craniotomies (chamber implantation) using levomethadone or rimadyl, depending on need. All procedures have been approved by the responsible regional government office [Niedersächsisches Landesamt für Verbraucherschutz und Lebensmittelsicherheit (LAVES)] under permit numbers 3392 42502-04-13/1100 and 33.19-42502-04-18/2823 and comply with German Law and the European Directive 2010/63/EU regulating use of animals in research.

### Neural recordings and preprocessing

Neural activity was recorded using a wireless data logging system (SpikeGadgets, CA, USA) controlled via an RF transceiver and synchronized by periodic timing pulses. Two pairs of 32-channel floating microelectrode arrays (FMAs; MicroProbes for Life Science, MD, USA) were implanted in each cortical region (two in primary motor cortex, M1, and two in dorsal premotor cortex, PMd) in monkeys B and J (fig. S1F). In monkey K, two 32-channel FMAs were implanted in M1 and two 96-channel Utah arrays (Blackrock Neurotech, Salt Lake City, UT, USA; customized 12 × 8 layout) were implanted in PMd (fig. S1 E and F). FMA electrodes were staggered in lengths ranging from 1.5 to 7.1 mm, whereas Utah array electrodes were uniformly 1.5 mm long (fig. S1E). Neural signals were recorded using a 128-channel headstage for monkeys B and J, and a 256-channel headstage for monkey K (SpikeGadgets, San Francisco, CA, USA). Signals were sampled at 30 kHz and stored locally on memory cards during each recording session, then transferred offline for analysis. Behavioral task events, generated by the task controller, were transmitted to the Main Control Unit (MCU; SpikeGadgets) to enable event synchronization. Recording sessions were managed using Trodes (SpikeGadgets), and neural data were subsequently aligned with task event timestamps using the DataLogger GUI (SpikeGadgets).

Neural data was preprocessed as follows. Line noise frequencies were identified by mean of Fourier transform and removed with an elliptical filter. Spike waveforms were detected with a negative threshold of 3.5 signal standard deviations and automatically sorted by mean of a customized version of WaveClus (*51*). Spike density functions were computed by convolving the spike counts with a Gaussian kernel with 50 ms standard deviation (400ms total kernel size) and resampled at 200Hz (5ms time bin). Both single-unit and multi-unit activity were included in the analyses and are collectively referred to as “units” hereafter.

We used a semi-automatic method for curating and merging units across sessions. This method consisted of four steps and was applied on each channel separately. First, the session with the most units for the channel under analysis was selected. Second, each unit of the selected sessions was assigned a default index and then compared one by one to the units of the following session. Specifically, to compare the average waveforms of the pair, three indexes where extracted: the Pearson correlation coefficient obtained by correlating the two waveforms; the difference in the waveform amplitude; the mean absolute deviation (MAD) computed on the difference between the two waveforms. The unit with the higher correlation coefficient, lower amplitude difference and lower absolute deviation of waveform differences was identified as the best match by majority vote across these three criteria and assigned to the reference unit. Third, we verified that each unit identity was assigned correctly by inspecting the quality of its waveform and its firing pattern across sessions. Specifically, we verified that (1) the unit waveform had a physiologically plausible shape (fig. S10A) and (2) that it was modulated (or not) by task parameters in a consistent fashion across all sessions (fig. S10B). When this was not the case, said unit was excluded. Fourth and lastly, a unit was excluded if its firing rate was lower that 5Hz between the movement onset and offset.

The units thus identified and selected, were analyzed to find walking- and choice-related activity, as described in the following sections.

### SVM decoding of choice from waking trajectories

To quantify how early in the trial it was possible to predict the monkeys’ choice from behavior in both task conditions (WHILE and BEFORE), we decoded target choice from walking trajectories using a linear support vector machine (SVM) classifier. For each session, monkey, and condition, the center-of-mass (CoM) x- and y-positions were extracted for all successful trials. Because trials varied in duration, decoding was performed in spatial rather than temporal coordinates. The y-dimension of the walking path was discretized into contiguous 20-cm bins spanning the common y-range across trials and monkeys. Within each y-bin, the mean x-position and the instantaneous movement direction were computed for each trial. This resulted in a trial-by-bin matrix of x-values and direction values, padded with NaNs for bins not reached by a given trial.

Choice labels (left or right) were assigned at the trial level. Choice decoding was then performed independently for each y-bin using all non-NaN values from all trials at that bin. A linear SVM classifier was trained to predict choice from x-position and movement direction using a stratified k-fold cross-validation (5 folds). To ensure reliable estimation, bins with fewer than five trials per class were excluded. Class imbalance was addressed by weighting trials inversely proportional to class frequency in the training set. Decoding accuracy was computed as the mean proportion of correctly classified trials across folds. Statistical significance was assessed using a one-tailed permutation test (100 permutations), in which class labels were randomly shuffled within each bin and decoding was repeated using identical cross-validation splits. The 95th percentile of the permutation-derived null distribution was used as the significance threshold, and decoding accuracies exceeding this value were considered significant (P < 0.05). This procedure yielded a spatially resolved estimate of when and how accurately, along the walking path, choice could be inferred from behavior alone, separately for the WHILE and BEFORE conditions, in all monkeys.

### Walking modulation

To identify walking-modulated units, we quantified the relationship between neural activity and limb velocity during steady-state locomotion. We aligned neural and behavioral time series to movement onset (MtOn). We selected the starting point of the epoch of interest for our analysis from 500ms after MtOn, to exclude the standing up movement. Since movement times differed across monkeys (fig. S2 B and F), the end of the time window was determined individually for each monkey as 90% of the shortest movement duration across trials (Monkey K: 3045ms; Monkey B: 3261ms; Monkey J: 2334ms). This conservative walking time window contained movement data with symmetrical sinusoidal wrist-speed patterns. As shown in Fig. 2D, the walking cycle was locked to MtOn and emerged as a stereotypical pattern across trials. For each trial across both task conditions (BEFORE and WHILE), we extracted the velocity profile of the right wrist. The walking-cycle duration was estimated for each monkey from the inter-peak interval of the average wrist velocity profile across trials (Monkey K: 954ms; Monkey B: 1156ms; Monkey J: 931ms). For each neural unit, we computed the normalized cross-correlation between the trial-by-trial spike-density function and wrist velocity, using a symmetric lag window corresponding to 160% of the monkey-specific walking cycle (Monkey K: 1526ms; Monkey B: 1850ms; Monkey J: 1490ms). This yielded, for each unit and effector, a trial-by-lag cross-correlation matrix.

Units were classified as walking-modulated when the cross-correlation profile showed a robust rhythmic structure (fig. S5). Specifically, the mean cross-correlation profile across trials was required to meet four criteria: (i) the number of correlation peaks was at least the number expected from the monkey-specific walking cycle; (ii) the maximum correlation exceeded 0.7; (iii) the mean peak-to-trough range exceeded 0.10; and (iv) the median absolute deviation of the trial-wise maximum-correlation lag was < 1 s, ensuring that peak latencies were consistent across trials. The expected number of peaks was defined as the analysis-window duration divided by the walking-cycle duration, minus one. These thresholds were chosen empirically to identify units with strong, rhythmic and trial-consistent modulation. The prevalence of walking-modulated units was computed separately for M1 and PMd.

### Choice modulation

Choice-modulated neurons were identified by comparing firing rates between left- and right-choice trials during the 2 s following disclosure of the target values (CUE), pooling trials across all sessions in which a given neuron was recorded. In the BEFORE condition, this window included the CUE epoch and the beginning of the delay period, during which the monkey could select and maintain its target choice while seated. In the WHILE condition, the same window captured target-choice formation and its behavioral expression during locomotion. In the BEFORE we also assess choice modulation in a late post-choice time window, defined individually for each monkey (monkey K: CUE+6s to CUE+8s, monkey B: CUE+7s to CUE+9s) to account for differences in movement times (fig. S2 B and D).

To compare firing rates across time for left and right choices, we used a cluster-based permutation test, which accounts for multiple comparisons across time points and unequal sample sizes between groups. For each time point, statistical differences were assessed using a two-sided Mann–Whitney U test. To further account for group size imbalances and temporal dependencies, group labels were randomly permuted across trials in 100 iterations to generate a null distribution of cluster sizes formed by consecutive significant time points (p < 0.05). Clusters in the observed data were deemed significant if their size exceeded the 95th percentile of the null distribution.

A neuron was classified as choice-modulated if the firing rate (averaged within the time window defined above) for left and right trials differed significantly (two-sided permutation test based on the Mann–Whitney U statistic, 100 iterations).

The percentage of choice-modulated channels was computed separately for M1 and PMd. Differences in the percentage of modulated neurons between M1 and PMd were assessed using Fisher’s exact test applied to a 2 × 2 contingency table containing the number of modulated and non-modulated neurons in each area. Differences in the percentage of modulated neurons between choice and post-choice windows for the BEFORE condition were assessed using a two-sided exact McNemar test for paired binary data. The test evaluated whether the number of neurons that gained modulation differed from the number that lost modulation between epochs.

Lastly, we estimated which channels were modulated by both choice and walking to quantify the functional overlap observed in each brain area in the WHILE condition.

### Choice modulation effect size

Population-level choice modulation was quantified using a bias-corrected variance estimate (*52*) that accounts for trial-to-trial sampling variability. For each neuron, firing rates were averaged across the selected time window separately for left- and right-choice trials, and the signed choice effect was calculated as:

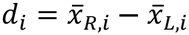

where *x̅_R,i_* is the mean firing rate of neuron *i* for right-choice trials, and *x̅_L,i_* for left-choice trials. The sampling variance associated with this difference was estimated as:

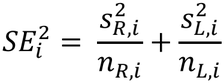

where 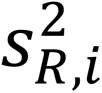 and 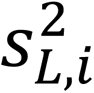 are the trial-wise firing-rate variances and *n_R_*_,*i*_ and *n_L_*_,*i*_ the corresponding numbers of trials. Across neurons, the observed variance of the signed choice effects was corrected for sampling variability as:

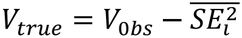

Where *V_true_* = *Var*(*d_i_*). The bias-corrected population effect size was then defined as

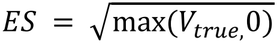

and, therefore, reflects the estimated across-neuron variability in choice-related firing-rate differences after accounting for finite-trial sampling noise.

To determine whether the observed differences in bias-corrected population effect size between M1 and PMd exceeded those expected by chance, we performed a neuron-label permutation analysis. Within each monkey and analysis epoch, M1 and PMd neurons were pooled and randomly reassigned to two pseudo-areas while preserving the original number of neurons in each area. For each of 10,000 random reassignments, the bias-corrected population effect size was recomputed for each pseudo-area. Area differences were quantified as:

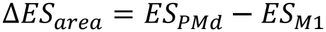

Differences between choice and post-choice epochs were assessed using an epoch-label permutation analysis. For neurons represented in both epochs, choice and post-choice labels were randomly exchanged within neuron. Neurons represented in only one epoch were pooled and randomly reassigned between epochs while preserving the original number of unmatched neurons in each epoch. For each of 10,000 permutations, the bias-corrected population effect size was recomputed for each epoch, and the difference was quantified as:

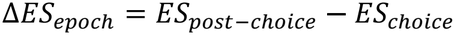

Two-sided permutation p-values were calculated as the proportion of shuffled assignments producing an absolute difference equal to or larger than the observed difference. The 95th percentile of the absolute shuffled differences was used as the significance threshold.

### SVM classifier of choice from neural activity

To investigate whether stable representations of distant targets could be found in our brain areas of interest, we used a linear support vector machine (SVM) classifier to predict the monkeys’ choice. For each session, all successful trials were selected and labeled according to target choice. Neural data for each trial were aligned to the event of interest (CUE and MtOn for BEFORE trials; CUE for WHILE trials) and binned in 250-ms intervals with a 50-ms sliding step within the selected time window (BEFORE: from CUE-1s to CUE+8s, from MtOn-3s to MtOn+4s; WHILE from CUE-2s to CUE+2s). The binned data were divided into training and test sets using a stratified 5-fold cross-validation. For each fold, neural activity in the training set was z-scored for each unit within each session; the same mean and standard deviation were then applied to z-score the test set. For each brain area, principal component analysis (PCA) was applied to the normalized training data, retaining all components with eigenvalues greater than or equal to one (Kaiser criterion). To limit overfitting, we retained a minimum of five and a maximum of fifteen components, as including additional components did not yield further improvements in decoding accuracy. Both training and test data were projected into the retained PCA space.

An SVM classifier was trained separately for M1 and PMd using the reduced neural data and the corresponding labels. To account for class imbalance, trials were weighted inversely proportional to class frequency in the training set. Decoding accuracy for each fold was computed as the proportion of correctly predicted labels, and accuracies were averaged across folds to obtain a session-level estimate. Overall decoding accuracy was computed as a weighted mean across sessions, with weights proportional to the number of trials per session. Statistical significance was assessed using a one-tailed permutation test (100 iterations). A single cross-validation partition was generated for each session and permutation and reused across all time windows. The 95th percentile of the permutation-derived null distribution was used as the significance threshold, and decoding accuracies exceeding this value were considered significant (P < 0.05).

### Bayesian model for detecting change points and time of commitment

To detect change points in the monkey’s target preference along each walking trajectory, we built an analysis pipeline combining an empirical change-point prior estimation and subsequent Bayesian inference to refine the change points using a model that explicitly incorporates monkey body movement and fluctuation noise. We estimate empirical priors for change points as the inflection points in the difference between the projections of the CoM velocity towards each target (fig. S7 B and C). The velocity vector was estimated from the smoothed CoM trajectories confined to the 2D plane. If we did not obtain an empirical change-point prior after cue presentation, we added one with mean 0.2s after the cue.

For the Bayesian model, the 2D velocity vector is decomposed into the instantaneous velocity direction and its magnitude (speed). The idea of the change-point estimation is that both these scalar timeseries are roughly constant, unless a behavioral change happens (*53*). However, the velocity vector of the center-of-mass showed two additional non-random features: oscillations in both direction and magnitude as well as drifts in the direction. The oscillations originate from the walking pattern that results in a weight shift (direction), when switching from one arm to the other, and a speed change (magnitude) when moving forward. These oscillations were very regular and hence could be directly incorporated into a model of a smooth velocity direction and magnitude. The drift in the angle originates from the behavior of monkeys to prefer walking close to walls and was added to the model. Finally, we also incorporated an estimation of the random fluctuations of velocity direction and magnitude in the model. Each candidate change point was assigned a time (prior is the empirical estimate), a direction preference (prior is bimodal Beta distribution), and a plausibility (prior is bimodal logit-normal distribution) to be inferred. As likelihood, we used a Student-t distribution with ν=4. The model was fitted to the data via MCMC sampling with PyMC (NUTS HMC). We checked convergence of independent chains via the R-hat statistic.

From the posterior distributions, we extracted the maximum-likelihood estimates (MLE) for each change point (time, preference). To estimate the MLE time from a rugged distribution, we first identified the MLE from the timing distribution with 100ms bin size, and only then the MLE within this range from the timing distribution at 1ms bin size. This approach improved robustness relative to computing the mode over the full 1ms distribution. To estimate the MLE preference (left, right, or none), we computed the mode of the direction distribution and quantified its prevalence by computing the fraction of samples supporting the mode after rounding. If this fraction was higher than 0.55, the change point was labeled according to its mode (left or right), otherwise was labeled as a case of absence of preference (none).

Using this approach, we obtained several possible change points for each trajectory when the monkey adjusted its walking path more than once. Importantly, detection of a change point did not always reflect a change in target preference, but could also confirm the current preference through an additional path adjustment towards the same target. We then selected the time of commitment (TOC) amongst these change points, as the point that reflected the moment when the monkey made its final turn towards the chosen target (fig. S7C). Based on the latency of the TOC relative to the CUE, we defined four TOC classes (fig. S7D). TOCs were defined as “timely” within 1.5s after CUE onset. If more than one change point was detected within this time window for the chosen target, the first was designated as the TOC. When no timely TOC was found, the first change point expressing preference for the chosen target was selected. If this point could be found at the very beginning of the trajectory (i.e., within 200ms after movement onset), it was labeled as “bias”, otherwise it was labeled as “early” TOC. Lastly, in the rare case none of this point was found and there was a change point following the 1.5s after the reward cue, this point was selected and labeled as “late” TOC. Monkeys would change their walking path in reaction to the appearance of the reward information in at least 50% (fig. S7 D and E) of their trials to either express a first preference (in case of no initial bias), or to correct or confirm a preexisting preference (i.e., initial bias or “early” TOC). We could therefore further classify these timely TOCs as “first choice”, “change of mind” and “confirmation”.

For our TOC aligned neural analysis in Fig. 3 and Figs. S7-8 we used the timely TOCs only, as we were interested in investigating the reward-informed decision-making. For the decoding analysis, however, all change points were included to map the change in preference along each trial trajectories on a continuous fashion.

### PCA analysis

To investigate the population dynamics for choice and walking M1 and PMd, we used a two-stage dimensionality reduction approach. For each brain area, first we performed a session-wise Principal Component Analysis (PCA), and then we aligned the first dimensions that explain the most variance across sessions, by applying Multiway Canonical Correlation Analysis (MCCA).

To perform session-wise PCA, trials were grouped according to the monkey’s chosen target (left or right), and the number of trials was equalized by random subsampling to match the condition with fewer trials. This selection was performed independently for each session and condition. We averaged the spike densities across trials for each unit and condition and concatenated them (units x (time bins x condition)) to form a 2D input matrix. We set the dimensionality of the PCA output space to 6, as at least 95% of the variance was consistently explained within this number of dimensions.

After performing PCA, we aligned the first 3 dimensions from all sessions into a common space using MCCA. PCA scores were first z-scored across time per component, and the per-component mean and standard deviation (μ/σ) were stored and reused when projecting single trials into each session’s 3D PCA space. MCCA was then applied to the session PC time series to obtain shared axes and session-specific projection matrices (*54*). Component signs were aligned across sessions before pooling. The single-trials where then projected from their session-specific PCA space into the newly found shared space using the MCCA projection matrices. For each shared MCCA component, we computed inter-session correlation (ISC), to quantify cross-session consistency in the shared space. To obtain this index, we computed the session-wise average of the re-projected trials for each condition (left and right) and then performed a pairwise correlation (Pearson r) across all session pairs, excluding self-pairs. All correlation coefficients were Fisher z-transformed, averaged, and then back-transformed to r to avoid the bias/inflation that occurs when averaging raw correlations. Across-session mean r values for left and right trials were averaged, to obtain a unique ISC index for each MCCA dimension. Lastly, we matched each shared MCCA component to the most similar PC in each session. For every session, we correlated each PC with each shared component separately for condition (left and right), averaged the unsigned correlation coefficients across conditions, and formed a PC × shared-component similarity matrix (3×3). We then selected a one-to-one mapping (no PC reused) by choosing the highest-scoring PC for each shared component. This mapping was then used to compute the session-averaged variance (AV) explained by the matched PCs for each shared component. The AV across multiple dimensions was quantified and reported as cumulative-averaged variance (CAV). An example of the session-wise PCA trajectories projected into the shared three-dimensional MCCA space is shown in fig. S8A. The separation of two neural trajectories was quantified with the Euclidean distance in state space. Statistical significance of trajectory separation was assessed using a cluster-based permutation test to account for repeated testing across time. For each pairwise comparison, we computed the Euclidean distance between group-mean trajectories at each time point. A null distribution was obtained by randomly permuting trial labels 100 times and recomputing the distance between permuted group means. Time points were considered pointwise significant when the observed Euclidean distance between group means exceeded 95% of the distances obtained after permutation of trial labels. To account for repeated testing across time, contiguous pointwise-significant time points were grouped into clusters, and clusters were retained only when their size exceeded the 95th percentile of the permutation-derived maximum cluster-size distribution.

### Rotational dynamic and choice modulation indexes

To quantify the extent of rotational dynamics in the three selected shared dimensions obtained by mean of our PCA-MCCA analysis, we used a residual rotation index (RI), which quantifies whether trajectories consistently turn in the same direction over time, at net of their linear progression. First, we mean-centered the trajectories and extracted the angular change across time (Δθ). Then, we computed and index which measured whether the trajectory consistently turns in the same direction over time as the proportion of the net directional change over the total unsigned change:

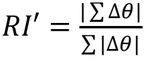

This approach yields near-zero values for back-and-forth or non-rotational trajectories and near-one values for coherent clockwise or counterclockwise rotation. We then penalized non-periodical rotation dynamics by scaling the RI’ by the proportion of full-angular turns (or periods) present in the data and the real value of 2.5 turns (i.e. walking steps) observed in the behavior. Next, we quantified linearity using an index that captures whether the trajectory progresses monotonically along its dominant axis of motion, identified as the first principal component of the 2d trajectory:

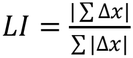

Lastly, to isolate rotational structure independent of linear progression, we defined a residual rotation index RI by as:

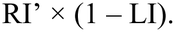

RI was computed separately for leftward and rightward trajectories and then averaged.

To quantify how strongly left and right choice trials diverged in the three-dimensional shared space identified with PCA-MCCA analysis, we computed a choice separation index (CSI). This index was defined as the rapport of the Euclidean distance between left and right trial averages (d_real_), and the maximum choice-independent Euclidean distance between all trials (d_max_):

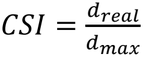

Specifically, d_max_ was defined as the 90th percentile of all pairwise Euclidean distances computed across the combined set of points from both mean trajectories (i.e., across all time points from both choices).

To determine whether the observed differences in RI and CSI between M1 and PMd exceeded those expected by chance, we performed a neuron-label permutation analysis. Within each recording session, M1 and PMd neurons were pooled and randomly reassigned to two pseudo-areas while preserving the original number of neurons in each area. For each of 100 random reassignments, we repeated the complete PCA–MCCA analysis using the same parameters as for the original data and recomputed RI and CSI from the resulting three-dimensional shared trajectories. Area differences were quantified as:

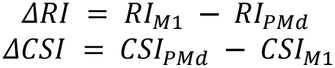

such that positive values corresponded to the predicted direction for both indices. One-sided permutation p-values were calculated as the proportion of shuffled assignments producing a difference equal to or larger than the observed difference. The 95th percentile of the 100 shuffled values was used as the significance threshold.

### Decoding of continuous behavior and target preference

To investigate which features of walking- and choosing-behavior are represented in our brain areas of interest, we used a XGBoost decoder for continuous variables, and a XGBoost classifier for categorical variables (*55*) as implemented in the Neural_Decoding toolbox (*56*; https://github.com/KordingLab/Neural_Decoding).

Neural and behavioral data was preprocessed as follows. First, two groups of kinematic variables were extracted: the angle and x and y position of the right wrist relative to the body (reference system with neck as center and spine collinear to the y axis); the angle and x and y position of the monkey’s body in the room. Additionally, to decode the monkey’s target preference along the path, we created a continuous readout of the monkeys’ preference along the trials’ walking trajectories, i.e. a categorical variable representing switches between preferring the right (1) or left (-1) target, inferred from the detected change points along the path (fig. S7B). Time points in which no preference was expressed (label 0) were excluded from this analysis because they occurred too rarely to support reliable decoding. These behavioral variables and the neural spiking activity were binned at a 50ms resolution using non-overlapping time windows to preserve the temporal independence between consecutive samples. Behavioral variables were averaged within each bin, whereas the neural spikes were summed.

Firstly, we selected all WHILE trials and cropped them from 500ms after movement onset until 500 ms before movement offset. To generate a continuous sequence of single-trial data while avoiding abrupt transitions between trials, we used a stitching procedure with alternating trial reversal. Specifically, we grouped trials by choice direction (left or right) and, within each group, sorted them by the x-coordinate of their endpoints. Following an “outer-to-inner” order, we then concatenated trials in an alternating temporal order (forward, then reversed etc.) such that the continuous sequence moved smoothly from the central start position toward a target and back. The left and right continuous sequences were then interleaved to obtain a single continuous trajectory alternating between left and right choices (see “real trajectories, all” in fig. S9B).

Decoding was performed separately for each brain area (M1 and PMd), monkey, session, and task condition. Before decoding, we z-scored the neural data and mean-centered the behavioral variables. The decoding window was defined from 5 bins (250ms) before, from 5 bins (250ms) after the current time bin, summing to a total size of 550ms (including the current bin). The use of a symmetric time window was imposed by the trial stitching approached used. An 8-fold cross-validation procedure was used. For each fold, an XGBoost regressor was trained using fixed hyperparameters (max_depth = 3, num_round = 289, eta = 0.13), selected empirically to balance accuracy and generalization. Decoder performance was quantified as the coefficient of determination (R²) between predicted and true behavioral time series on held-out test data, averaged across folds. This value was averaged across folds, to obtain one estimate for each session and monkey.

Additionally, we predicted the preferred target (categorical variable) by mean of a XGBoost classifier. In this case, we used a 5-fold cross-validation procedure to account for the lower variability (as compared the continuous movement kinematics) in preference switches along the path. The classification accuracy was computed individually for left and right choices and averaged first between the two predicted classes, and then across folds. This way, we obtained a prediction accuracy for each session and monkey. Lastly, for to aid comparison between the prediction accuracy for target preference and the R² prediction accuracy of the kinematics decoder, we scaled the prediction accuracy thus obtained so that chance level is 0 and maximum accuracy is 1. This step allowed us also to correct for small differences in left and right preference sample distributions across folds. In fact, chance level was not assumed at 50% but computed based on the occurrences of left and right preference in each test sample.

To compare decoding performance between PMd and M1, we computed, for each variable, the difference between the median decoding performance across sessions in PMd and M1 and normalized it by the maximum absolute difference between the two areas across all variables. Positive values indicate stronger decoding in PMd, whereas negative values indicate stronger decoding in M1. For each monkey, decoding performance was tested against zero separately for each area using one-sided Wilcoxon signed-rank tests, and M1 and PMd were compared for each variable using paired two-sided Wilcoxon signed-rank tests. For the latter test, P values were corrected for multiple comparisons using the Holm method. Corrections were applied separately within wrist and body variable families, while target preference was treated separately.

### Independence of target preference representation from body-movement kinematics

To test whether PMd activity contained target preference information beyond that available from body kinematics, we compared two nested XGBoost classifiers. The Body model predicted left versus right target preference from centre-of-mass position in room coordinates (x_B_ and y_B_) and spine orientation (θ_B_). The Body+PMd model used the same three kinematic variables together with PMd activity. The two models were trained and evaluated on identical samples and cross-validation partitions, using the same preprocessing, normalization, classifier parameters and performance metric. For each session, performance was calculated as the mean balanced accuracy across five test folds. The contribution of PMd was quantified as the difference in accuracy between the Body+PMd and Body models.

Because PMd activity itself contains information about body position and orientation, a positive gain could arise if the neural inputs provided additional body-related signal, rather than body-independent target preference information. We therefore performed an additional analysis in which target preference was decoded from PMd activity after matching body kinematics between left and right target preferences.

For each session, time points were first labeled according to target preference. We then defined a three-dimensional kinematic space comprising x_B_, y_B_ and θ_B_ and partitioned each dimension into 20 bins, using common bin edges calculated from the pooled left- and right-preference samples. Each time point was assigned to a joint kinematic bin according to its values along all three dimensions. Within each joint bin, equal numbers of left- and right-preference samples were randomly selected, with the number determined by the less frequent preference. Bins containing samples from only one preference were excluded. This procedure produced identical left- and right-preference sample counts within every retained joint kinematic bin, thereby removing differences in the binned joint distribution of body position and orientation (fig. S9D). Subsampling was performed using a fixed random seed to ensure reproducibility, and the resulting mask was applied identically to PMd activity and target preference labels before decoding.

Kinematic matching substantially reduced the available data (monkey K: 9%; monkey B: 5%; monkey J: 5%). We therefore used three-fold rather than five-fold cross-validation for the matched analysis. Target preference was decoded exclusively from PMd activity, with all other aspects of the decoding pipeline—including feature construction, normalization, classifier parameters and performance metric—kept identical to the unmasked neural decoding analysis. Statistical analyses were performed across sessions separately for each monkey. For the nested-model comparison, the Body+PMd minus Body accuracy gain was tested against zero using a one-sided Wilcoxon signed-rank test. For the matched analysis, mean balanced accuracy was tested against the binary-classification chance level of 0.5 using a one-sided Wilcoxon signed-rank test. Effect size was computed using rank-biserial correlation (r_rb_).

---

**Fig. S1.**
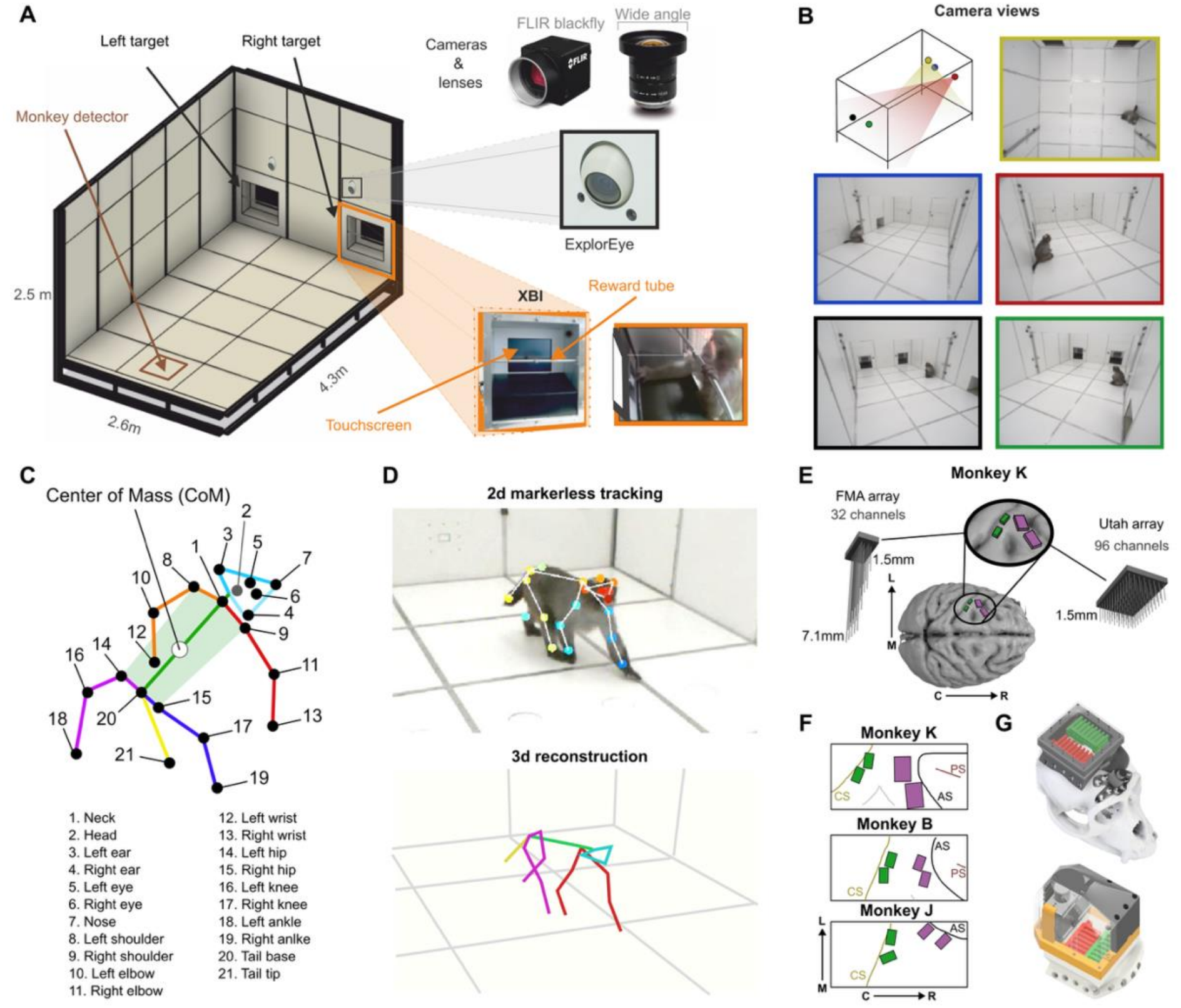
Experimental setup, motion tracking and neural recordings. (**A**) The Exploration Room, a setup for wireless neural recording and video-based behavioral tracking. (**B**) Five camera views used for behavioral monitoring and offline motion tracking. (**C**) Twenty-one body keypoints tracked offline using DeeplLabCut, and center-of-mass estimation by averaging neck (1) shoulders (8,9) start tail (20) and hips (14,15). (**D**) Example video frame with tracked keypoints (top) and corresponding 3D-reconstructed skeleton viewed from the same perspective (bottom). (**E**) MRI-based reconstruction of monkey K’s brain showing array types, dimensions, and implantation sites. (**F**) Schematics of left-hemispheric recording sites in M1 (green) and PMd (purple) for all three right-handed monkeys. AS: arcuate sulcus, CS: central sulcus, PS: principal sulcus. (**G**) Example of monkey K’s chronic implant (top) and recording cap used to mount the SpikeGadgets headstage for wireless recording (bottom).

**Fig. S2.**
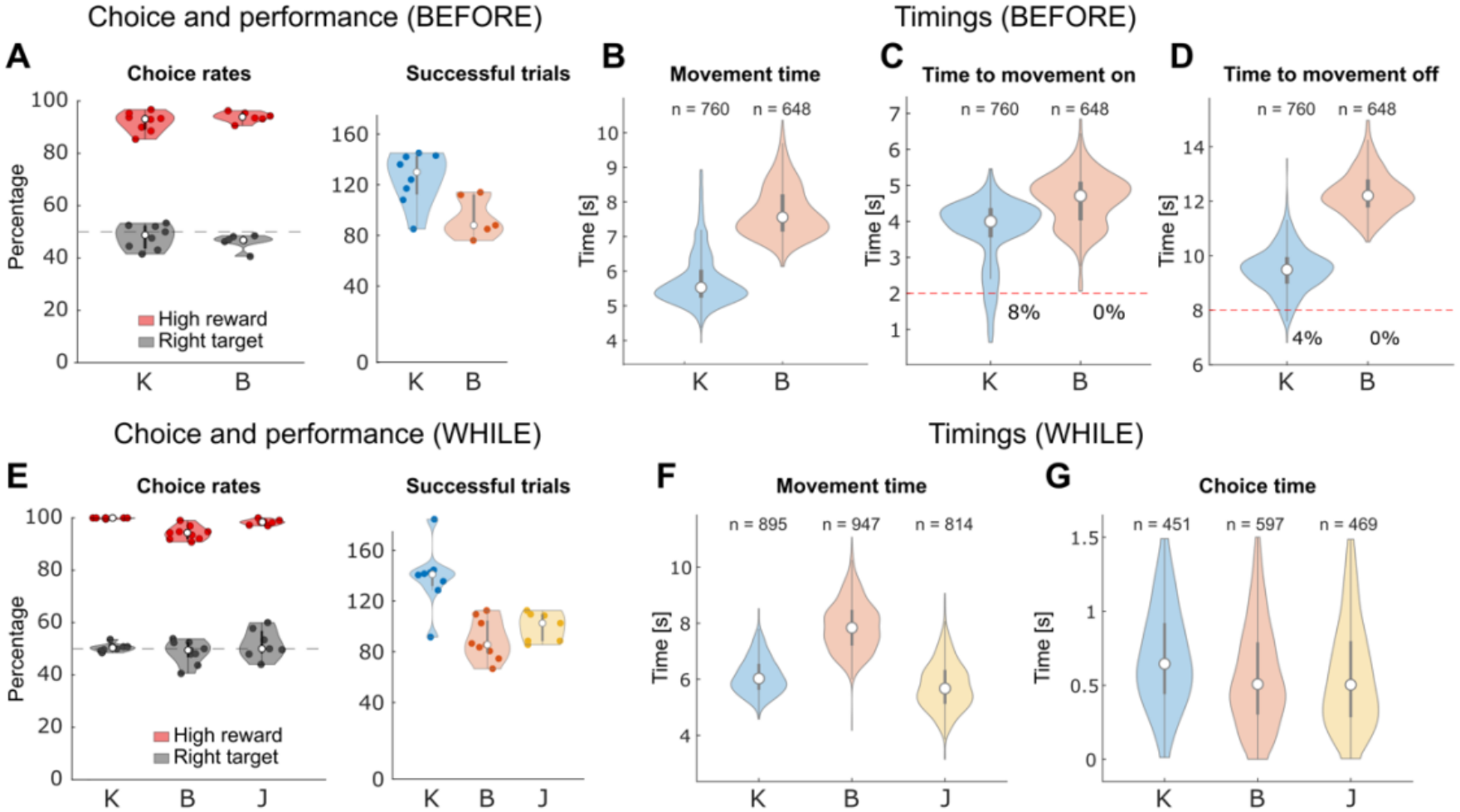
Behavioral performance and timing distributions in the BEFORE and WHILE conditions. (**A**) Left: Choice rates in the BEFORE condition. Percentage of trials in which the high-reward target was selected (red, reward-driven choice), and percentage of trials in which the right target was selected (gray, location-driven choice), shown separately for each monkey (monkey K, B and J). The dashed gray line indicates chance level (50%). Right: Number of successful trials per session. (**B**) Distribution of movement times in the BEFORE condition, defined as the time between walking onset and offset. (**C**) Time from cue onset to walking onset in the BEFORE condition. The dashed red line indicates the end of the CUE aligned epoch used for choice modulation analysis (choice epoch) in Fig.1 C to E. Percentages indicate the fraction of trials in which movement onset occurred in the choice epoch. (**D**) Time from cue onset to walking offset in the BEFORE condition. The dashed red line indicates the end of the CUE aligned epoch used for decoding in Fig.1F Percentages indicate the fraction of trials in which movement onset occurred within this time window. (**E**) Choice rates and trial numbers in the WHILE condition. (**F**) Distribution of movement times in the WHILE condition. (**G**) Distribution of choice times in the WHILE condition defined as the time between CUE onset and time-of-commitment (TOC). Only trials with a timely TOC are included (see Materials and Methods).

**Fig. S3.**
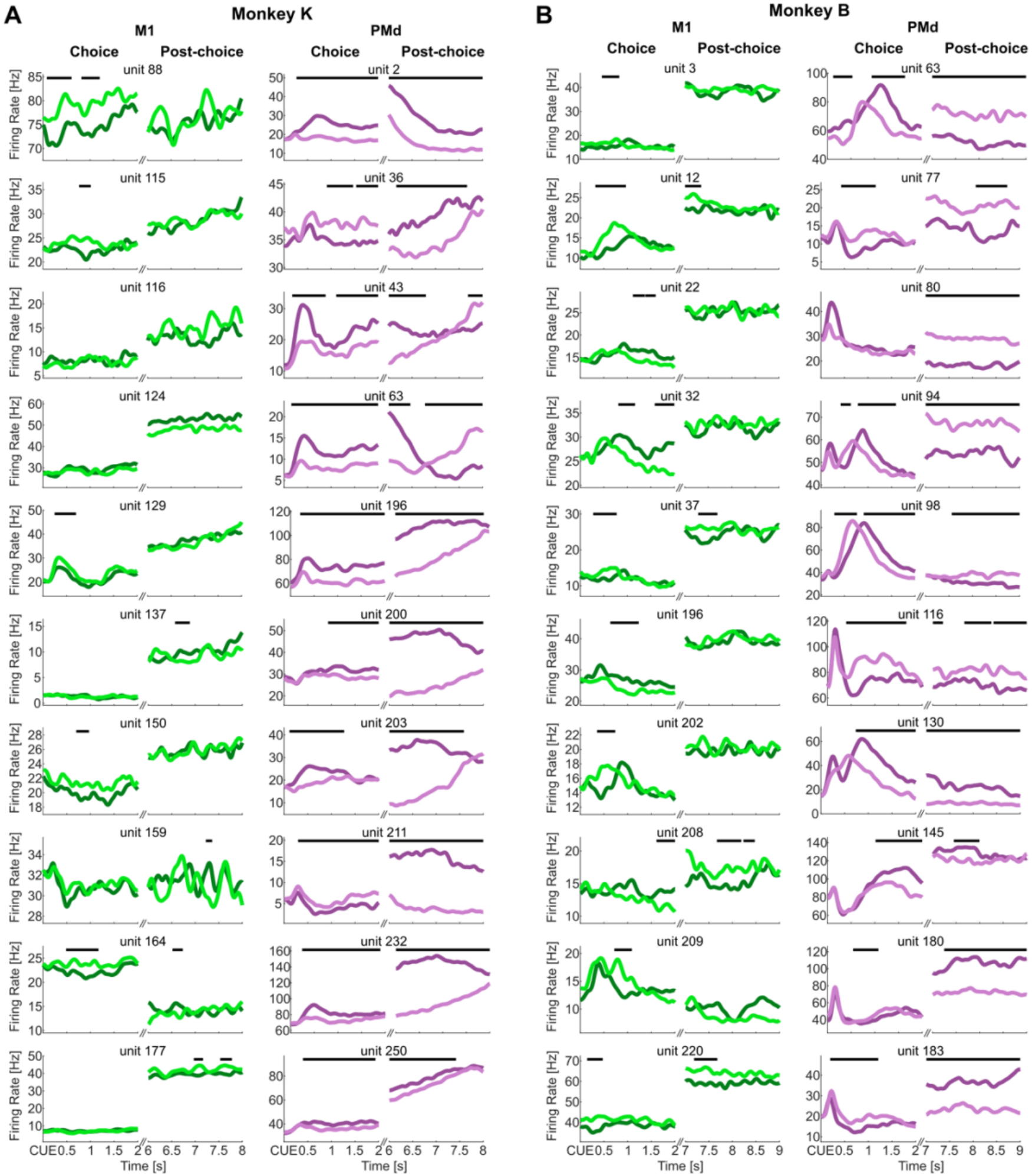
Example choice-modulated neurons in the BEFORE condition. Average firing rates for left- and right-choice trials, aligned to cue onset, for example M1 and PMd neurons during the choice and post-choice time windows, for (**A**) monkey K and (**B**) monkey B. The black horizontal lines indicate significant difference between left and right choice (time-resolved cluster-based two-sided Mann–Whitney U test, 100 permutations).

**Fig. S4.**
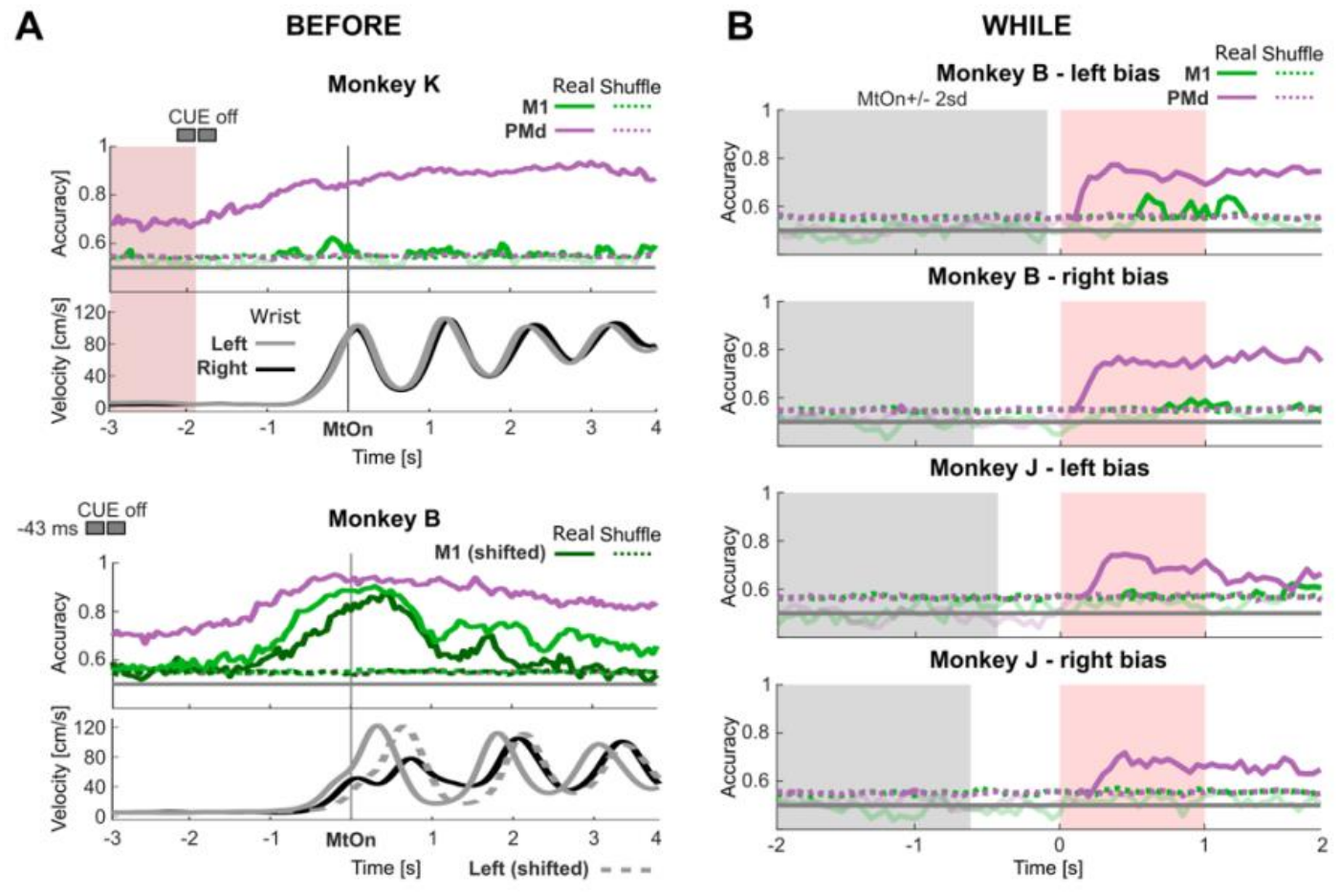
Controls for SVM choice decoding. (**A**) Choice decoding (time-resolved SVM classifier) in the BEFORE condition aligned to movement onset (MtOn, from -3 s to + 4s), with corresponding mean wrist-velocity traces for left- and right-choice trials. In monkey B, but not monkey K, wrist velocity differed in phase between left- and right-choice trials, consistent with the marked difference in initial movement direction between left and right choices in this monkey. We therefore estimated the temporal lag between the two wrist-velocity profiles and shifted neural activity for left-choice trials by the same lag to reduce the contribution of movement-phase differences to decoding. Repeating the decoding analysis after this correction reduced M1 decoding accuracy (see darker green line in Monkey B, top, corresponding to shift of left choice data, shown as gray dashed line in Monkey B, bottom). Dotted lines indicate the significance threshold obtained from shuffled data (95th percentile) for each brain area; decoding accuracy below threshold is shown as transparent lines. (**B**) Choice decoding in the WHILE condition aligned to CUE (from -2s to +2s), performed separately for trials with leftward and rightward initial movement biases in monkeys B and J. Conventions as in panel A.

**Fig. S5.**
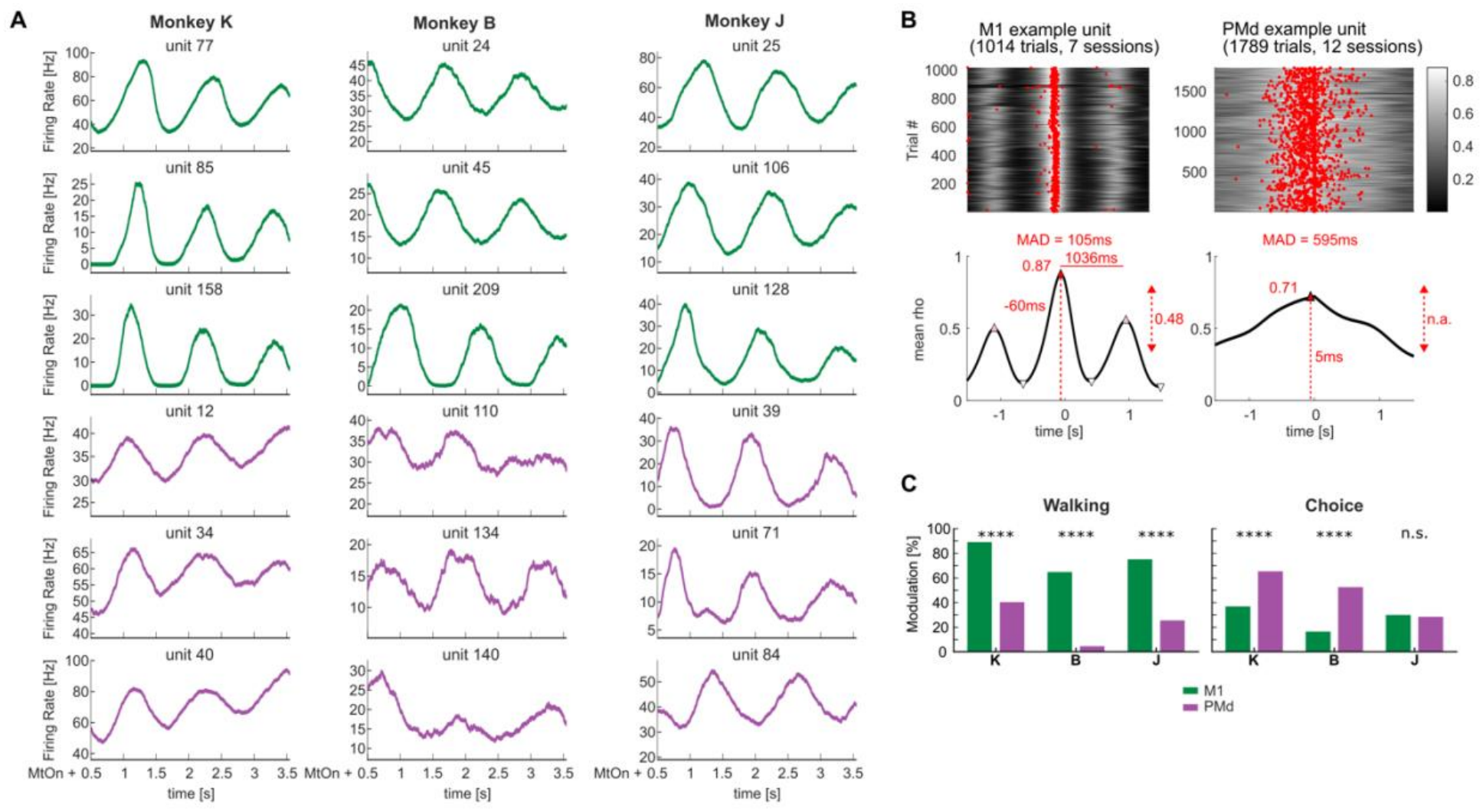
Walking and choosing modulation. (**A**) Example walking-modulated neurons from M1 and PMd in monkeys K, B and J. Firing rates are aligned to movement onset and shown from 0.5 s after MtOn to emphasize steady-state locomotion. (**B**) Cross-correlation matrices for the M1 and PMd example units shown in Fig. 2. Top, trial-by-trial cross-correlations between firing rate and limb velocity, aligned to movement onset (MtOn). Red dots indicate the maximum correlation for each trial. Units were classified as walking-modulated only when the following four criteria were met: number of cross-correlation peaks > 2, maximum correlation > 0.7, peak-to-trough range > 0.10 and median absolute deviation (MAD) of maximum-correlation lag < 1 s. Bottom, mean cross-correlation coefficient (rho) across trials. (**C**) Percentage of walking-modulated neurons (left) and choice-modulated neurons (right) in M1 and PMd for each monkey. Significance levels indicate comparisons between areas (one-sided Fisher’s exact test). ****, p < 0.0001; n.s., not significant.

**Fig. S6.**
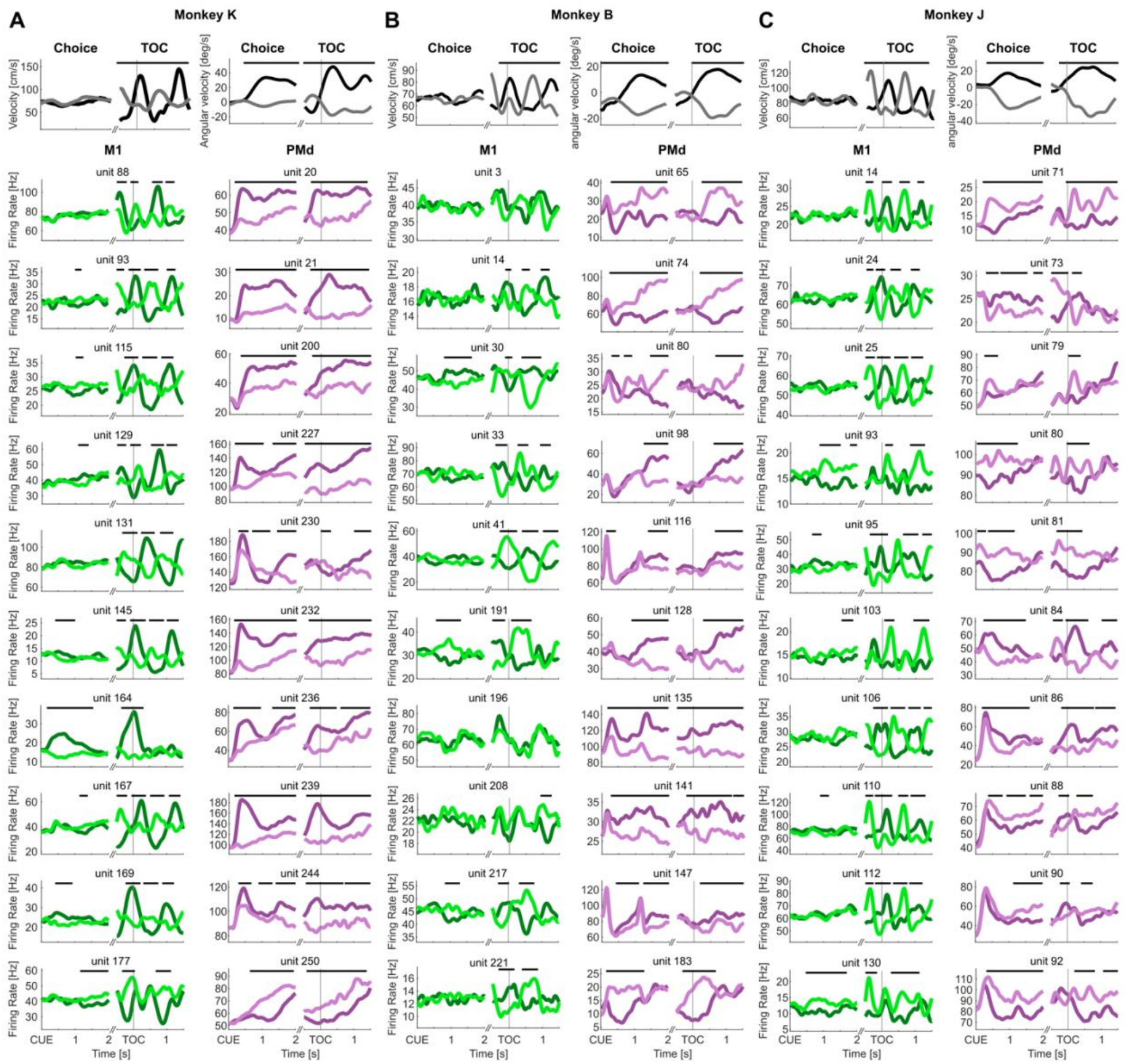
Examples of choice-modulated neurons in the WHILE condition. Mean right-wrist velocity, change in body orientation (spine angle relative to the room), and firing rates of example M1 and PMd neurons for left- and right-choice trials, aligned to cue onset (CUE) and time of commitment (TOC), for (**A**) monkey K, (**B**) monkey B and (**C**) monkey J. The black horizontal lines indicate significant difference between left and right choice (time-resolved cluster-based two-sided Mann–Whitney U test, 100 permutations).

**Fig. S7.**
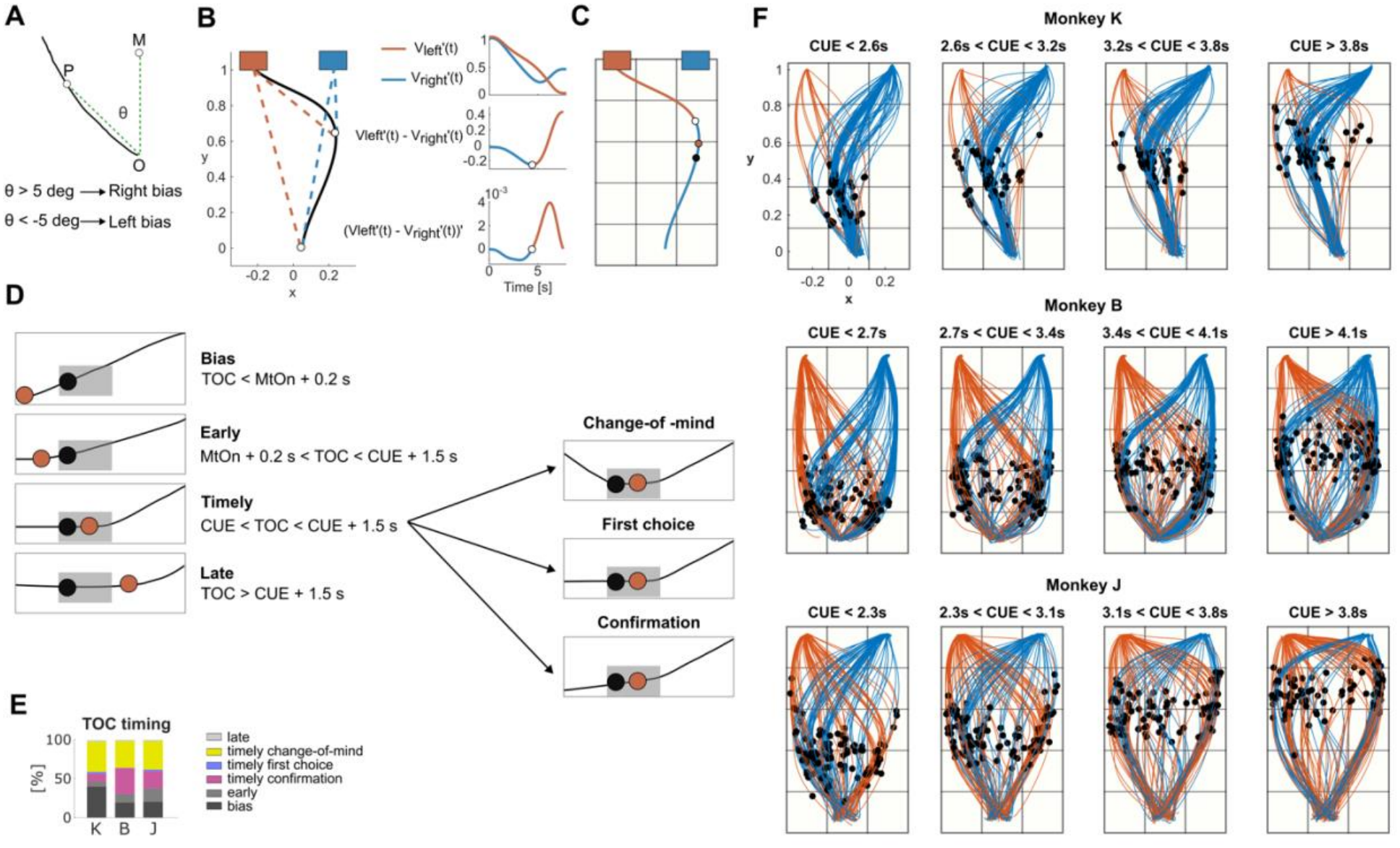
Estimation of change points and time commitment (TOC). (**A**) Schematic of initial-bias estimation. Initial bias was quantified from the angle θ between the forward room axis (OM) and the early CoM movement direction (OP), averaged across the first 1.5 s after movement onset. Trajectories with θ < −5° were classified as left-biased, those with θ > 5° were labelled as right-biased. (**B**) Example trajectory illustrating the identification of candidate change points. Candidate change points (white circles) were detected as zero crossings of the derivative of the difference in the relative speed of approach to the left and right targets. (**C**) Bayesian refinement of the candidate change point shown in B. The example trajectory illustrates cue onset (black), candidate change point used as prior (white), and the TOC estimated by the Bayesian model (orange). (**D**) Schematic of TOC-based trial classification. A TOC was considered timely when it happened between CUE and CUE+1. If no timely TOC was detected, a TOC was classified as either bias, when occurring within 200 ms after movement onset, or early, when occurring between this interval and cue onset. If no earlier change point was detected, change points occurring after CUE+1.5 s were classified as late TOCs. (**E**) Proportion of TOC-based trial classes for all monkeys. (**F**) Trajectories from all monkeys, grouped according to cue-onset latency. Black dots indicate the estimated TOC for each trial. Cue-onset intervals correspond to quartiles of the cue-latency distribution for each monkey.

**Fig. S8.**
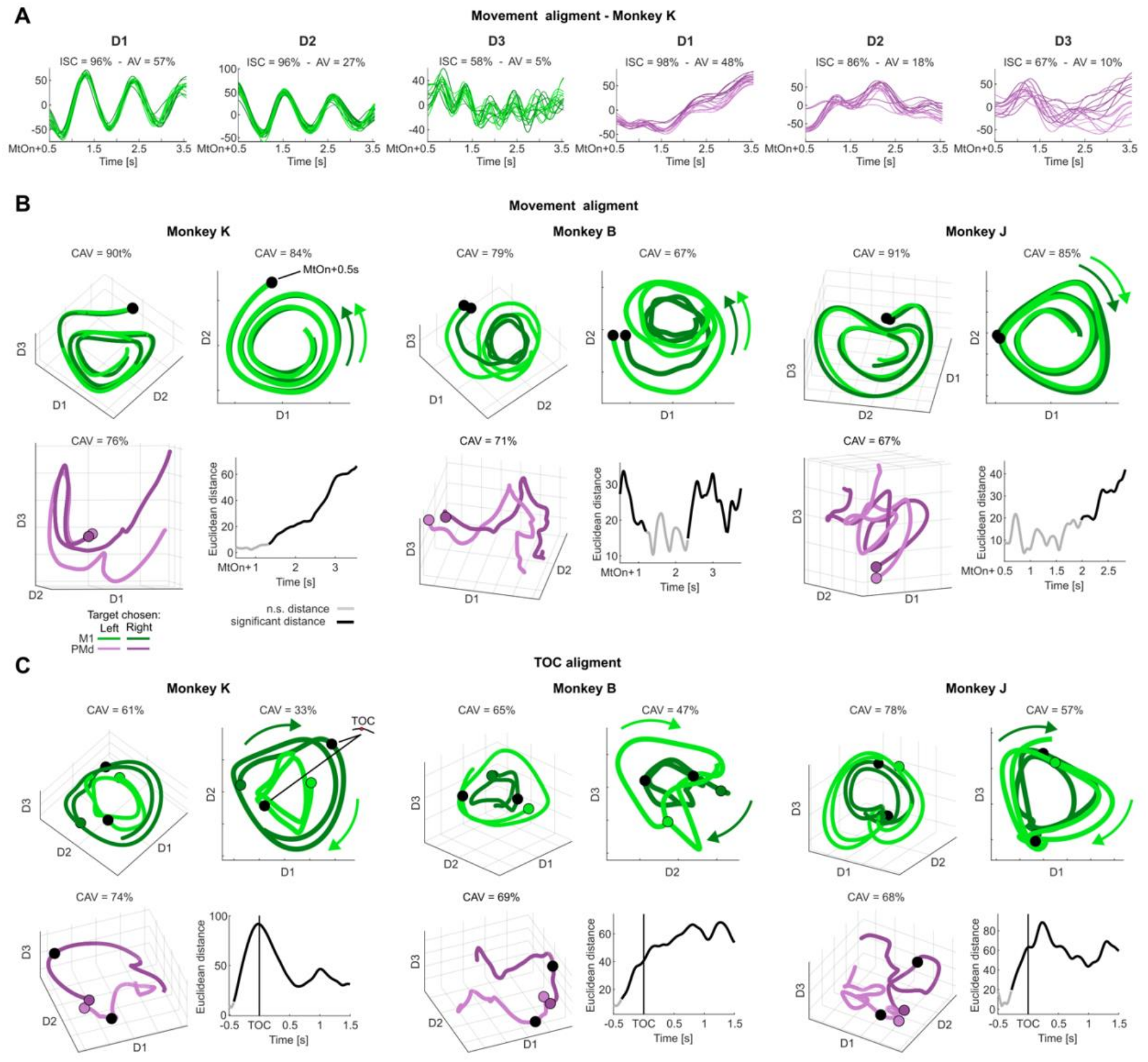
Population dynamics for walking and choice across monkeys. (**A**) Example of session-wise population trajectories in the shared MCCA space. Three-dimensional population activity obtained by PCA for each recording session was projected into a shared space identified using MCCA. Here we show the projections for an example monkey (K) and alignment condition (movement onset, MtOn). Top and bottom rows show M1 and PMd, respectively, with each line representing one session. Values above each panel indicate the inter-session correlation (ISC) for the corresponding shared dimension and the session-averaged variance explained (AV) by the matched PCA component. (**B**) Population dynamics aligned to movement onset (MtOn+0.5 s) for all monkeys, obtained using PCA and MCCA and shown separately for M1 and PMd. Left, trajectories in the first three shared dimensions. Right, first two shared dimensions for M1 and Euclidean distance between left and right trajectory for PMd, as in Fig. 3A. Left- and right-choice trajectories are averaged across trials. Gray segments indicate periods without a significant separation between left- and right-choice trajectories. Monkey K: 444 left trials, 451 right trials; Monkey B: 485 left trials, 462 right trials; Monkey J: 390 left trials, 424 right trials. (**C**) Population dynamics aligned to the time of commitment (TOC; −500 ms to +1.5 s) for all monkeys. Graphical conventions are the same as in panel a. Monkey K: 72 left trials, 379 right trials; Monkey B: 281 left trials, 316 right trials; Monkey J: 270 left trials, 199 right trials.

**Fig. S9.**
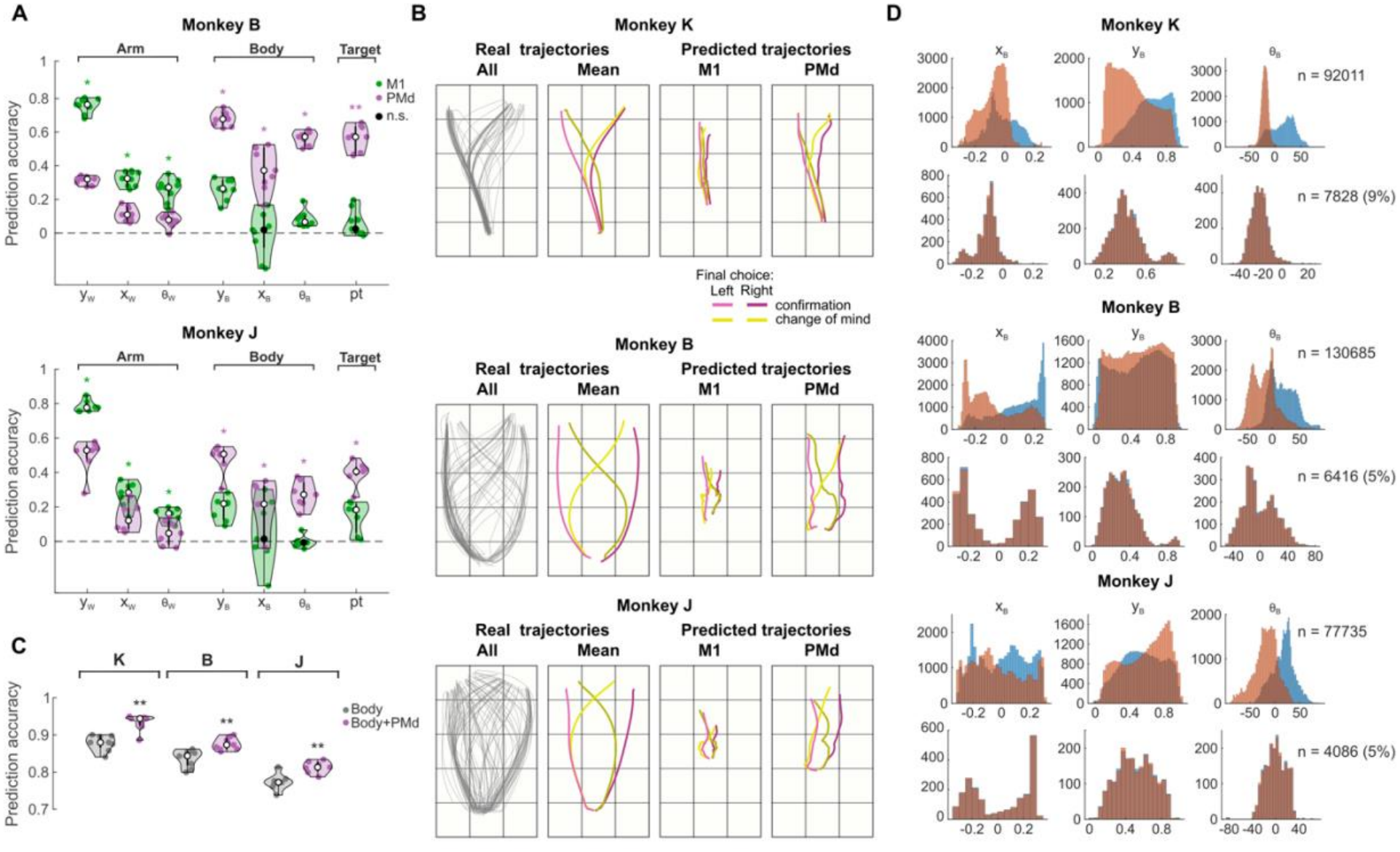
Continuous decoding for monkey B and J and body kinematic distributions. (**A**) Continuous decoding of arm movement, body movement and target preference for monkeys B and J. Graphical conventions are the same as in Fig. 4B. Dots indicate individual sessions. Black median dots indicate a non-significant difference from zero (one-sided Wilcoxon signed-rank test against zero, see tables S 10 to 12). (**B**) Real and decoded walking trajectories for all monkeys. Left: real walking trajectories used for decoding after concatenation of cropped single-trial trajectory segments (see Methods), and their average grouped by the four combinations of initial preference and final target choice. Right: trajectories decoded from M1 and PMd activity. Data is shown for one example session for each monkey. (**C**) Target-preference decoding accuracy for the model based on body kinematics (Body) to the model combining body kinematics and PMd activity (Body+PMd; one-sided Wilcoxon signed-rank test) (**D**) Distributions of body position (x_B_, y_B_) and body orientation (θ_B_) for left- and right-target trials for all monkeys before (top) and after (bottom) kinematics mathcing. All samples were grouped into 3D bins defined by the three variables x_B_, y_B_ and θ_B_ and they were randomly selected within each bin to obtain equal numbers of samples for left and right target preference. n indicates the number of samples before and after matching, with the percentage of retained samples shown in parentheses. ** = p < 0.01

**Fig. S10.**
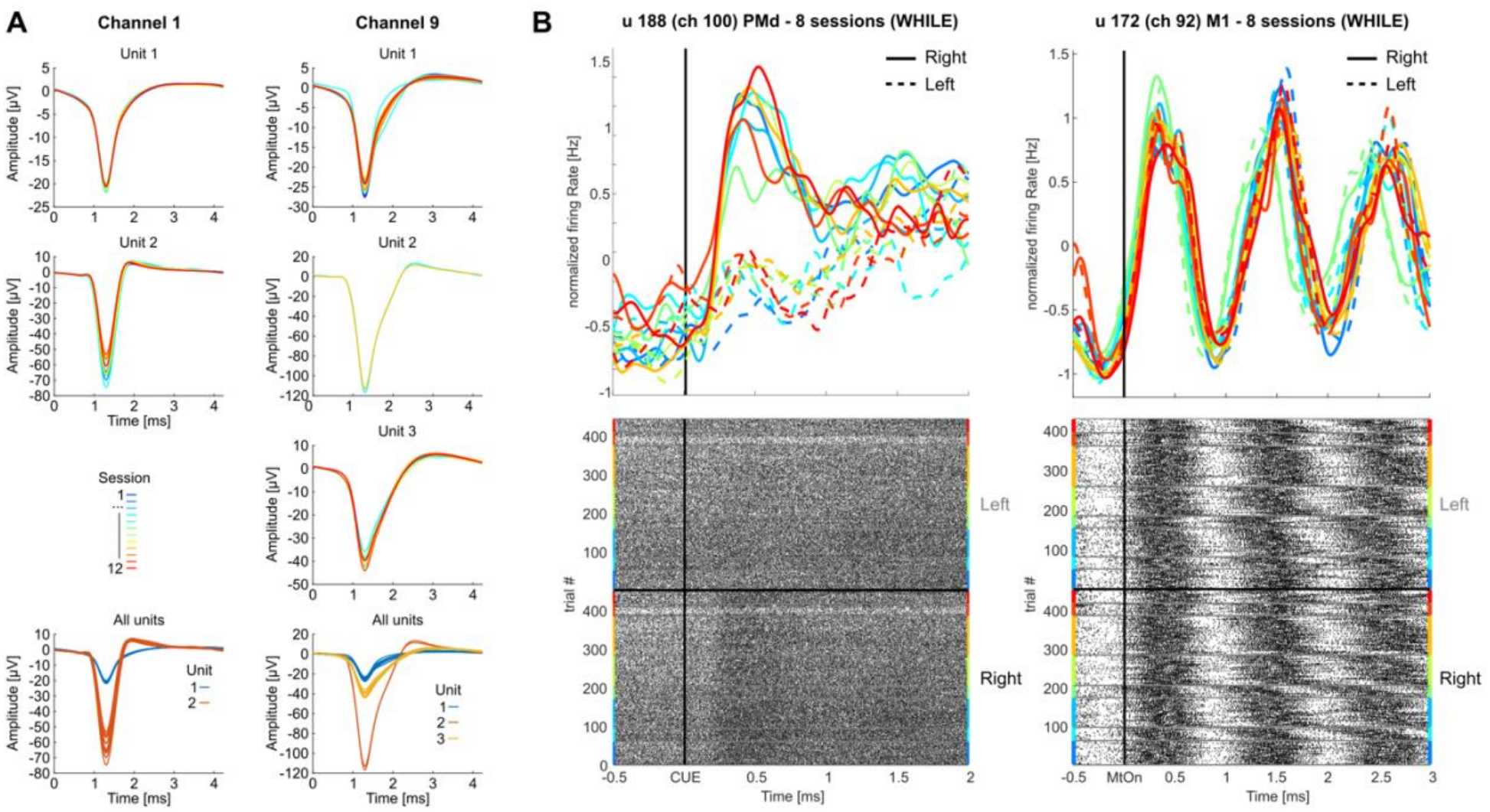
Semi-automatic tracking of unit identity across sessions. (**A**) Example units tracked across sessions on two recording channels from monkey K. Average spike waveforms are shown for each unit and session in which the unit was identified. Bottom: waveforms from all units on each channel, color-coded by unit identity, illustrating waveform-based separation between simultaneously recorded units. (**B**) Example PMd and M1 units tracked across eight sessions in the WHILE condition in monkey K. Top: normalized firing-rate for right- and left-choice trials across sessions. Bottom: trial-by-trial spike rasters sorted by final choice. Vertical black lines indicate cue onset for the PMd example and movement onset for the M1 example. Unit identity was verified by stable waveform shape (A) and consistent firing patterns across sessions (B).

**Table S1.** Bias-corrected population choice effect size in the BEFORE condition compared between areas. We compared the population choice effect size between M1 and PMd during the choice epoch (Fig. 1e, left). Differences were assessed separately for each monkey using two-sided neuron-label permutation tests with 10,000 permutations. We report the effect size for each area, the observed difference (PMd − M1), median and interquartile range (IQR) of the null distribution, the 95% null threshold, and P value.

| **Monkey** | **M1** | **PMd** | **Difference** | **Null median** | **Null IQR** | **Threshold** | **P** |
|---|---|---|---|---|---|---|---|
| K | 0.39 | 2.44 | 2.04 | 0.02 | -0.28, 0.32 | 0.84 | <0.0001 |
| B | 0.59 | 3.26 | 2.66 | 0.02 | -0.49, 0.54 | 1.45 | 0.0004 |

**Table S2.**
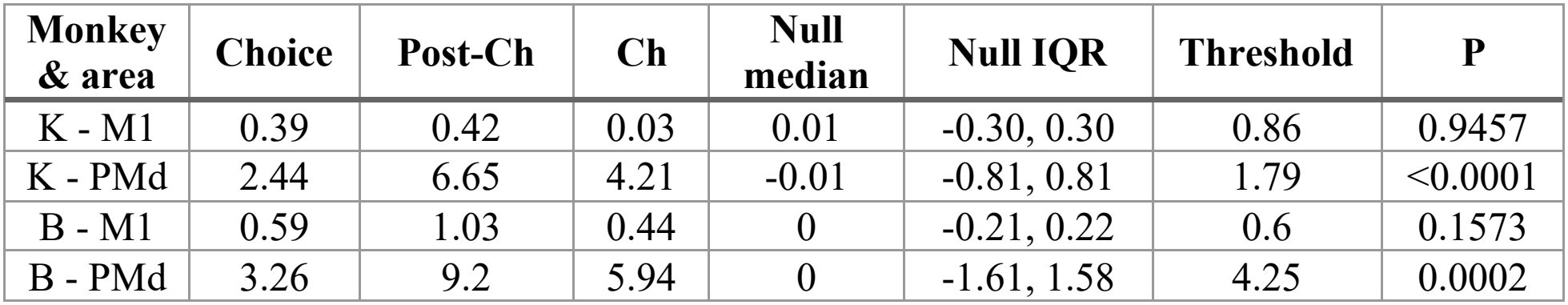
Bias-corrected population choice effect size in M1 and PMd in the BEFORE condition compared between epochs. We compared the population choice effect size between the choice and post-choice epochs separately for M1 and PMd (Fig. 1e, right). Differences between epochs were assessed separately for each brain area and monkey using two-sided epoch-label permutation tests with 10,000 permutations. We report the effect size for each epoch, the observed difference (post-choice − choice), median and interquartile range (IQR) of the null distribution, the 95% null threshold, and P value.

| **Monkey & area** | **Choice** | **Post-Ch** | **Ch** | **Null median** | **Null IQR** | **Threshold** | **P** |
|---|---|---|---|---|---|---|---|
| K - M1 | 0.39 | 0.42 | 0.03 | 0.01 | -0.30, 0.30 | 0.86 | 0.9457 |
| K - PMd | 2.44 | 6.65 | 4.21 | -0.01 | -0.81, 0.81 | 1.79 | <0.0001 |
| B - M1 | 0.59 | 1.03 | 0.44 | 0 | -0.21, 0.22 | 0.6 | 0.1573 |
| B - PMd | 3.26 | 9.2 | 5.94 | 0 | -1.61, 1.58 | 4.25 | 0.0002 |

**Table S3.** Bias-corrected population choice effect size in the WHILE condition compared between areas. We compared the population choice effect size between M1 and PMd after CUE onset (Fig. 2f). Differences between areas were assessed separately for each monkey using two-sided neuron-label permutation tests with 10,000 permutations. We report the effect size for each area, the observed difference (PMd − M1), median and interquartile range (IQR) of the null distribution, the 95% null threshold, and P value.

| **Monkey** | **M1** | **PMd** | **Difference** | **Null median** | **Null IQR** | **Threshold** | **P** |
|---|---|---|---|---|---|---|---|
| K | 1.10 | 6.03 | 4.94 | 0.08 | -0.71, 0.88 | 2.11 | <0.0001 |
| B | 0.90 | 5.22 | 4.32 | 0.08 | -0.73, 0.90 | 2.05 | <0.0001 |
| J | 0.80 | 3.05 | 2.23 | -0.01 | -0.63, 1.46 | 1.46 | 0.0017 |

**Table S4.** Neuron-permutation test. We tested whether the observed differences in rotation index (RI) and choice separation index (CSI) between M1 and PMd exceeded those expected by chance by randomly reassigning neurons to two pseudo-areas while preserving the original area sizes (Fig. 3e). The analysis was repeated for 100 permutations separately for each monkey. We report the observed M1 and PMd values, observed difference, median, interquartile range (IQR) of the null distribution, 95th-percentile null threshold, and one-sided permutation P value.

| **Monkey** | **Index** | **M1** | **PMd** | **Difference** | **Null median** | **Null IQR** | **Threshold** | **P** |
|---|---|---|---|---|---|---|---|---|
| K | RI | 0.70 | 0.04 | 0.66 | 0.00 | -0.02, 0.04 | 0.07 | 0.01 |
| B | RI | 0.51 | 0.03 | 0.48 | 0.00 | -0.01, 0.02 | 0.02 | 0.01 |
| J | RI | 0.63 | 0.04 | 0.59 | 0.00 | -0.17, 0.14 | 0.46 | 0.01 |
| K | CSI | 0.13 | 0.69 | 0.56 | 0.11 | 0.05, 0.16 | 0.26 | 0.01 |
| B | CSI | 0.08 | 0.52 | 0.44 | 0.05 | 0.02, 0.08 | 0.14 | 0.01 |
| J | CSI | 0.10 | 0.32 | 0.22 | 0.01 | -0.09, 0.06 | 0.16 | 0.03 |

**Table S5.** Decoding accuracy comparison between M1 and PMd for monkey K. We compared decoding performance between M1 and PMd for each variable across matched recording sessions using two-sided Wilcoxon signed-rank tests (Fig. 4b). P values were Holm-corrected separately across wrist variables (y_W_, x_W_, θ_W_) and body variables (y_B_, x_B_, θ_B_), while target preference as treated separately. We report the median and interquartile range (IQR) for each area, Wilcoxon signed-rank test statistic (W), rank-biserial correlation effect size (r_rb_), and corrected P value. Positive r_rb_ values indicate stronger decoding in PMd and negative values stronger decoding in M1.

| **Variable** | **Area** | **Median** | **IQR** | **W** | **Effect size (r<sub>rb</sub>)** | **P (corrected)** |
|---|---|---|---|---|---|---|
| y<sub>W</sub> | M1 | 0.83 | 0.82, 0.85 | 0 | -1 | 0.0234 |
|  | PMd | 0.78 | 0.75, 0.80 |  |  |  |
| x<sub>W</sub> | M1 | 0.48 | 0.42, 0.51 | 3 | -0.83 | 0.0391 |
|  | PMd | 0.45 | 0.36, 0.51 |  |  |  |
| θ<sub>W</sub> | M1 | 0.31 | 0.29, 0.34 | 36 | 1 | 0.0234 |
|  | PMd | 0.45 | 0.38, 0.45 |  |  |  |
| y<sub>B</sub> | M1 | 0.54 | 0.50, 0.58 | 36 | 1 | 0.0234 |
|  | PMd | 0.92 | 0.91, 0.92 |  |  |  |
| x<sub>B</sub> | M1 | 0.05 | 0.03, 0.19 | 36 | 1 | 0.0234 |
|  | PMd | 0.6 | 0.54, 0.68 |  |  |  |
| θ<sub>B</sub> | M1 | 0.19 | 0.07, 0.26 | 36 | 1 | 0.0234 |
|  | PMd | 0.78 | 0.70, 0.80 |  |  |  |
| pt | M1 | 0.21 | 0.18, 0.29 | 36 | 1 | 0.0078 |
|  | PMd | 0.82 | 0.79, 0.84 |  |  |  |

**Table S6.** Decoding accuracy comparison between M1 and PMd for monkey B. Same analysis and reporting conventions as table S5.

| **Variable** | **Area** | **Median** | **IQR** | **W** | **Effect size (r<sub>rb</sub>)** | **P (corrected)** |
|---|---|---|---|---|---|---|
| y<sub>W</sub> | M1 | 0.75 | 0.72, 0.78 | 0 | -1 | 0.0117 |
|  | PMd | 0.31 | 0.27, 0.32 |  |  |  |
| x<sub>W</sub> | M1 | 0.32 | 0.27, 0.35 | 0 | -1 | 0.0117 |
|  | PMd | 0.11 | 0.07, 0.15 |  |  |  |
| θ<sub>W</sub> | M1 | 0.27 | 0.22, 0.29 | 0 | -1 | 0.0117 |
|  | PMd | 0.08 | 0.06, 0.10 |  |  |  |
| y<sub>B</sub> | M1 | 0.26 | 0.23, 0.31 | 45 | 1 | 0.0117 |
|  | PMd | 0.66 | 0.63, 0.70 |  |  |  |
| x<sub>B</sub> | M1 | 0.02 | -0.08, 0.12 | 45 | 1 | 0.0117 |
|  | PMd | 0.37 | 0.29, 0.50 |  |  |  |
| θ<sub>B</sub> | M1 | 0.06 | 0.05, 0.10 | 45 | 1 | 0.0117 |
|  | PMd | 0.56 | 0.51, 0.59 |  |  |  |
| pt | M1 | 0.02 | -0.00, 0.10 | 45 | 1 | 0.0039 |
|  | PMd | 0.56 | 0.47, 0.62 |  |  |  |

**Table S7.** Decoding accuracy comparison between M1 and PMd for monkey J. Same analysis and reporting conventions as table S5.

| **Variable** | **Area** | **Median** | **IQR** | **W** | **Effect size (r<sub>rb</sub>)** | **P (corrected)** |
|---|---|---|---|---|---|---|
| y<sub>W</sub> | M1 | 0.78 | 0.76, 0.81 | 0 | -1 | 0.0469 |
|  | PMd | 0.53 | 0.48, 0.56 |  |  |  |
| x<sub>W</sub> | M1 | 0.28 | 0.22, 0.33 | 0 | -1 | 0.0469 |
|  | PMd | 0.12 | 0.07, 0.19 |  |  |  |
| θ<sub>W</sub> | M1 | 0.16 | 0.12, 0.19 | 0 | -1 | 0.0469 |
|  | PMd | 0.05 | -0.02, 0.11 |  |  |  |
| y<sub>B</sub> | M1 | 0.22 | 0.13, 0.23 | 28 | 1 | 0.0469 |
|  | PMd | 0.51 | 0.47, 0.53 |  |  |  |
| x<sub>B</sub> | M1 | 0.01 | -0.05, 0.21 | 27 | 0.93 | 0.0469 |
|  | PMd | 0.22 | 0.03, 0.32 |  |  |  |
| θ<sub>B</sub> | M1 | -0.01 | -0.02, 0.00 | 28 | 1 | 0.0469 |
|  | PMd | 0.27 | 0.22, 0.34 |  |  |  |
| pt | M1 | 0.18 | 0.05, 0.22 | 28 | 1 | 0.0156 |
|  | PMd | 0.41 | 0.39, 0.43 |  |  |  |

**Table S8.** Decoding accuracy gain relative to zero. We tested whether adding PMd activity to the Body model produced a significant gain in target-preference decoding accuracy (Fig. 4d). The decoding-accuracy gain was tested against zero separately for each monkey using a one-sided Wilcoxon signed-rank test. We report the median and interquartile range (IQR), Wilcoxon signed-rank test statistic (W), rank-biserial correlation effect size (r_rb_), and P value.

| **Monkey** | **Median** | **IQR** | **W** | **n** | **Effect size (r<sub>rb</sub>)** | **P** |
|---|---|---|---|---|---|---|
| K | 0.053 | 0.046, 0.068 | 36 | 8 | 1 | 0.0039 |
| B | 0.043 | 0.018, 0.052 | 45 | 9 | 1 | 0.0020 |
| J | 0.047 | 0.025, 0.050 | 28 | 7 | 1 | 0.0078 |

**Table S9.** Target decoding accuracy relative to chance. We tested whether target-preference decoding remained above chance after performing the analysis on a sub-set of samples matched by body position and orientation for left and right preference (Fig. 4d). The decoding-accuracy gain was tested against chance (0.5) separately for each monkey using a one-sided Wilcoxon signed-rank test. We report the median and interquartile range (IQR), Wilcoxon signed-rank test statistic (W), rank-biserial correlation effect size (r_rb_), and P value.

| **Monkey** | **Median** | **IQR** | **W** | **n** | **Effect size (r<sub>rb</sub>)** | **P** |
|---|---|---|---|---|---|---|
| K | 0.82 | 0.71, 0.84 | 36 | 8 | 1 | 0.0039 |
| B | 0.57 | 0.56, 0.62 | 44 | 9 | 1 | 0.0039 |
| J | 0.51 | 0.48, 0.54 | 18 | 7 | 0.29 | 0.2891 |

**Table S10.** Decoding accuracy relative to zero for monkey K. We tested whether decoding performance for each variable was above zero separately in M1 and PMd using one-sided Wilcoxon signed-rank tests (Fig. 4b). We report the median and interquartile range (IQR), Wilcoxon signed-rank test statistic (W), rank-biserial correlation effect size (r_rb_), and corrected P value.

| **Area** | **Variable** | **Median** | **IQR** | **W** | **Effect size (r<sub>rb</sub>)** | **P** |
|---|---|---|---|---|---|---|
| M1 | y<sub>W</sub> | 0.83 | 0.82, 0.85 | 36 | 1 | 0.0039 |
|  | x<sub>W</sub> | 0.48 | 0.42, 0.51 | 36 | 1 | 0.0039 |
|  | θ<sub>W</sub> | 0.31 | 0.29, 0.34 | 36 | 1 | 0.0039 |
|  | y<sub>B</sub> | 0.54 | 0.50, 0.58 | 36 | 1 | 0.0039 |
|  | x<sub>B</sub> | 0.05 | 0.03, 0.19 | 31 | 0.72 | 0.0391 |
|  | θ<sub>B</sub> | 0.19 | 0.07, 0.26 | 35 | 0.94 | 0.0078 |
|  | pt | 0.21 | 0.18, 0.29 | 36 | 1 | 0.0039 |
| PMd | y<sub>W</sub> | 0.78 | 0.75, 0.80 | 36 | 1 | 0.0039 |
|  | x<sub>W</sub> | 0.45 | 0.36, 0.51 | 36 | 1 | 0.0039 |
|  | θ<sub>W</sub> | 0.45 | 0.38, 0.45 | 36 | 1 | 0.0039 |
|  | y<sub>B</sub> | 0.92 | 0.91, 0.92 | 36 | 1 | 0.0039 |
|  | x<sub>B</sub> | 0.6 | 0.54, 0.68 | 36 | 1 | 0.0039 |
|  | θ<sub>B</sub> | 0.78 | 0.70, 0.80 | 36 | 1 | 0.0039 |
|  | pt | 0.82 | 0.79, 0.84 | 36 | 1 | 0.0039 |

**Table S11.** Decoding accuracy relative to zero for monkey B. Same analysis and reporting conventions as table S10.

| **Area** | **Variable** | **Median** | **IQR** | **W** | **Effect size (r<sub>rb</sub>)** | **P** |
|---|---|---|---|---|---|---|
| M1 | y<sub>W</sub> | 0.75 | 0.72, 0.78 | 45 | 1 | 0.0020 |
|  | x<sub>W</sub> | 0.32 | 0.27, 0.35 | 45 | 1 | 0.0020 |
|  | θ<sub>W</sub> | 0.27 | 0.22, 0.29 | 45 | 1 | 0.0020 |
|  | y<sub>B</sub> | 0.26 | 0.23, 0.31 | 45 | 1 | 0.0020 |
|  | x<sub>B</sub> | 0.02 | -0.08, 0.12 | 24 | 0.07 | 0.4551 |
|  | θ<sub>B</sub> | 0.06 | 0.05, 0.10 | 45 | 1 | 0.0020 |
|  | pt | 0.02 | -0.00, 0.10 | 36 | 0.6 | 0.0645 |
| PMd | y<sub>W</sub> | 0.31 | 0.27, 0.32 | 45 | 1 | 0.0020 |
|  | x<sub>W</sub> | 0.11 | 0.07, 0.15 | 45 | 1 | 0.0020 |
|  | θ<sub>W</sub> | 0.08 | 0.06, 0.10 | 44 | 0.96 | 0.0039 |
|  | y<sub>B</sub> | 0.66 | 0.63, 0.70 | 45 | 1 | 0.0020 |
|  | x<sub>B</sub> | 0.37 | 0.29, 0.50 | 45 | 1 | 0.0020 |
|  | θ<sub>B</sub> | 0.56 | 0.51, 0.59 | 45 | 1 | 0.0020 |
|  | pt | 0.56 | 0.47, 0.62 | 45 | 1 | 0.0020 |

**Table S12.** Decoding accuracy relative to zero for monkey J. Same analysis and reporting conventions as table S10.

| **Area** | **Variable** | **Median** | **IQR** | **W** | **Effect size (r<sub>rb</sub>)** | **P** |
|---|---|---|---|---|---|---|
| M1 | y<sub>W</sub> | 0.78 | 0.76, 0.81 | 28 | 1 | 0.0078 |
|  | x<sub>W</sub> | 0.28 | 0.22, 0.33 | 28 | 1 | 0.0078 |
|  | θ<sub>W</sub> | 0.16 | 0.12, 0.19 | 28 | 1 | 0.0078 |
|  | y<sub>B</sub> | 0.22 | 0.13, 0.23 | 28 | 1 | 0.0078 |
|  | x<sub>B</sub> | 0.01 | -0.05, 0.21 | 17 | 0.21 | 0.3438 |
|  | θ<sub>B</sub> | -0.01 | -0.02, 0.00 | 9 | -0.36 | 0.8125 |
|  | pt | 0.18 | 0.05, 0.22 | 28 | 1 | 0.0078 |
| PMd | y<sub>W</sub> | 0.53 | 0.48, 0.56 | 28 | 1 | 0.0078 |
|  | x<sub>W</sub> | 0.12 | 0.07, 0.19 | 28 | 1 | 0.0078 |
|  | θ<sub>W</sub> | 0.05 | -0.02, 0.11 | 23 | 0.64 | 0.0781 |
|  | y<sub>B</sub> | 0.51 | 0.47, 0.53 | 28 | 1 | 0.0078 |
|  | x<sub>B</sub> | 0.22 | 0.03, 0.32 | 25 | 0.79 | 0.0391 |
|  | θ<sub>B</sub> | 0.27 | 0.22, 0.34 | 28 | 1 | 0.0078 |
|  | pt | 0.41 | 0.39, 0.43 | 28 | 1 | 0.0078 |

